# Stochastic Switching Between Coexisting Limit Cycles in Chemical Reaction Networks

**DOI:** 10.64898/2026.12.01.770641

**Authors:** Jingyi Ma, Naghmeh Akhavan, Sabina J. Haque

**Affiliations:** Department of Mathematics, University of Wisconsin–Madison, Madison, WI, USA; Department of Mathematics, University of Michigan, Ann Arbor, MI, USA; Center for the Study of Complex Systems, University of Michigan, Ann Arbor, MI, USA

**Keywords:** Chemical reaction networks, stochastic switching, multistability, periodic orbits, birth–death processes, first-passage times, large deviations, state confirmation

## Abstract

Noise-induced transitions between coexisting oscillatory states in chemical reaction networks involve both stochastic passage between regions associated with deterministic attractors and the subsequent establishment of sustained oscillatory dynamics. Distinguishing these events is essential for characterizing switching statistics and developing reduced stochastic descriptions. We investigate a three-species, nine-reaction mass-action network in which an autonomous bistable Schlögl-type controller modulates a Brusselator oscillator through unidirectional coupling. The deterministic system admits two orbitally asymptotically stable periodic orbits with distinct amplitudes and periods, together with an intermediate saddle periodic orbit. The autonomy of the controller permits an exact birth–death representation, from which we derive stationary probabilities, mean first-passage times, and large-volume asymptotics. The analysis reveals a volume-dependent reversal of stochastic state preference despite unchanged deterministic stability. To distinguish controller passage from confirmed oscillatory switching, we introduce state-confirmation criteria based on continuous residence and net rotational motion. We establish pathwise transition-count bounds and a lower bound on the exponential time scale of state qualification. Exact stochastic simulations demonstrate that continuous residence accounts for most of the transition filtering, while the additional rotation requirement has a comparatively small effect in the parameter regime considered. Over the investigated volume range, confirmed exit frequencies become increasingly close to the reciprocal controller mean first-passage times and less sensitive to the confirmation criteria. Furthermore, the confirmation procedure introduces a positive minimum residence duration, excluding an exact homogeneous two-state Markov description despite the Markovian nature of the underlying reaction network. These results establish an analytically tractable framework for separating the stochastic mechanism initiating a transition from the dynamical requirements governing its confirmation in multistable oscillatory systems.

## 1 Introduction

Multistability and oscillatory dynamics are commonly observed dynamical behaviors of nonlinear chemical and biological systems [1–3]. The coexistence of multiple attractors allows a system to exhibit qualitatively distinct long-term behaviors under identical parameter conditions, with the realized behavior of a given trajectory depending on the initial condition and its dynamical history [3–5]. In biological systems, such mechanisms arise in gene regulation, phenotypic switching, and biochemical signaling cascades [6–10]. Classical models of chemical reactions, such as the Brusselator [11] and the Schlögl model [12], provide analytically tractable examples of nonlinear dynamical systems that admit oscillatory dynamics and bistability, respectively.

At the deterministic level, the coexistence of distinct attractors can be specified by the structure of their invariant sets, their stability, and their basins of attraction. However, the deterministic dynamics of a biochemical reaction network emerge in the limit of large molecular populations at fixed concentrations [13]. Equivalently, such a deterministic dynamical system can be understood as the large-volume limit of its stochastic counterpart [13–15]. In finite-volume regimes, intrinsic fluctuations arising from individual reaction events can induce transitions between regions associated with different deterministic attractors. Stochastic mass-action reaction networks may converge to their deterministic counterparts in the large-volume limit on fixed finite time intervals, but noise-induced transitions may occur on longer volume-dependent timescales. Characterizing them would require knowledge of the underlying stochastic reaction mechanism, first-passage times, and large deviations [16, 17].

The Schlögl model provides a particularly illustrative example of the relationship between deterministic multistability and relative stochastic stability [18–21]. In the deterministic system, the dynamics may admit two stable equilibria. However, the stochastic counterpart has a unique stationary distribution, assuming irreducibility and positive recurrence. The steady state probabilities and persistence times associated with the basins of attraction of each deterministic equilibrium are not entirely determined by local linear stability. Instead, Vellela and Qian [18] demonstrated that changes in reaction volume and kinetic parameters can alter the relative stochastic stability of the two states in a bistable Schlögl system. Consequently, increasing the reaction volume does not simply suppress transitions between deterministic attractors, but it can also change their relative stochastic preference. The importance of altering reaction volume and kinetic parameters suggests that considering exact finite-volume statistics together with stability analysis in the large-volume limit is important in properly characterizing the system’s dynamical behavior.

For deterministic systems that admit multiple attracting periodic orbits, characterizing stochastic switching events introduces additional challenges. For example, when a stochastic trajectory first enters the deterministic basin of attraction of a periodic orbit, it can exhibit a variety of dynamical behaviors, such as transient excursions, incomplete oscillations, or relaxation towards a neighborhood of the closed orbit. If the stochastic trajectory can establish persistent oscillations, then intrinsic fluctuations may still affect the amplitude, frequency, and temporal coherence of oscillations [22]. Thus, the stability and the basin of attraction of a deterministic periodic orbit cannot capture stochastic oscillatory dynamics. Furthermore, stochasticity may influence different aspects of the resulting dynamics, as the first entry of a stochastic trajectory into the deterministic basin of attraction for a given periodic orbit and subsequently establishing sustained oscillations are distinct dynamical events.

Constructing chemical reaction networks admitting multiple stable limit cycles was studied recently by Erban and Kang [23]. In [23], the authors suggested identifying mechanisms for inducing controllable noise-driven switching between coexisting limit cycles as an area of future work. In the present work, we characterize exact finite-volume statistics for stochastic switching in a complementary CRN construction to that proposed in [23]. Specifically, we construct a nine-reaction mass-action network involving three chemical species, in which a Schlögl-type subsystem modulates the control parameter of a Brusselator oscillator through catalytic coupling. The coupling is unidirectional: the controller influences the oscillator dynamics, whereas the oscillator does not affect the evolution of the controller. The deterministic system’s structure produces a skew-product system whose periodic orbits are associated with the equilibria of the scalar controller. The structure of this system proves advantageous for developing an analytically tractable analysis of stochastic switching. The unidirectional coupling of the controller and the oscilator preserves the autonomy of the stochastic controller at every finite reaction volume. As a result, the molecular population of the controller is a birth–death Markov process, rather than an approximate projection obtained through averaging or time-scale reduction. Its stationary distribution, mean first-passage times, and first-passage distributions can therefore be characterized independently of the oscillator dynamics. The resulting controller statistics provide an exact reference against which transitions observed in the full stochastic reaction network can be evaluated.

The central question of this work is how stochastic passage between controller regions is related to a confirmed transition between deterministic oscillatory regimes. To distinguish transient excursions from sustained transitions, we determine state confirmation by considering both continuous residence of a trajectory in the target controller region with net rotational motion of the oscillator about the corresponding equilibrium of the planar Brusselator. These conditions allow for flexibility by identifying sustained oscillatory motion without requiring exact coincidence with the deterministic periodic orbit. We find that the distinction between controller passage and oscillatory state confirmation also has consequences for reduced stochastic descriptions. While the underlying molecular population process is Markovian, our state assignment criteria depends on the history of the stochastic trajectory. Specifically, the residence requirement introduces a positive minimum duration between successive confirmed transitions, which is incompatible with the exponential holding-time distribution of a homogeneous two-state continuous-time Markov chain with positive exit rates. Thus, the stochastic process describing confirmed oscillatory states does not inherit the Markovian property of the full reaction network.

The results developed in this work address three related problems. First, we characterize the deterministic periodic orbits and their stability, together with the exact finite-volume and large-volume stochastic dynamics of the autonomous controller. The controller analysis identifies a volume-dependent reversal of stochastic state preference and distinguishes the finite-volume behavior of stationary region probabilities from that of mean first-passage times. Second, we establish pathwise and first-passage bounds relating raw controller transitions to confirmed oscillatory switching. These bounds yield a rigorous connection between the quasi-potential barriers of the controller and the exponential time scales of state qualification. Third, we use exact stochastic simulations of the full reaction network to quantify the separate effects of residence and rotation requirements, investigate the volume dependence of confirmed switching frequencies, and characterize departures from exponential operational residence-time distributions. Our numerical results show that, for the parameter regime explored, continuous residence accounts for most of the difference between raw controller alternations and confirmed oscillatory transitions. The additional rotation requirement has a comparatively small effect on aggregate switching frequencies, although the two confirmation criteria need not identify the same individual visits. As the reaction volume increases over the investigated range, the confirmed exit frequencies become less sensitive to the confirmation criteria and increasingly close to the reciprocal exact controller mean first-passage times. These observations motivate, but do not establish, the conjecture that controller passage and confirmed oscillatory switching share the same leading exponential time scales in the large-volume limit. The resulting framework provides a reference for studying more general stochastic oscillatory systems, including networks with feedback, additional attracting states, or transitions between oscillatory and quiescent regimes.

## 2 Chemical model and deterministic oscillatory states

We consider a chemical reaction network in which a bistable Schlögl-type subsystem is unidirectionally coupled to a Brusselator oscillator through the modulation of its control parameter *B*. The autonomous dynamics of the Schlögl subsystem permit an exact finite-volume stochastic analysis of the controller, while the coupling establishes distinct oscillatory regimes in the deterministic system. The parameters are chosen such that the frozen Brusselator lies beyond its Hopf bifurcation for every positive controller concentration; here, the “frozen” Brusselator refers to the deterministic planar Brusselator system at a fixed controller concentration *s* = *s*_*_. Consequently, the two stable equilibria of the controller select two attracting periodic orbits, Γ_1_ and Γ_2_, with distinct amplitudes and periods. These orbits provide the deterministic reference states for the subsequent analysis of noise-induced switching. We establish the deterministic and stochastic formulations of the reaction network and characterize the existence and stability of its periodic orbits.

### 2.1 Deterministic Model and Equilibrium Structure

Let *X, Y*, and *S* denote three chemical species with concentrations *x, y*, and *s*, respectively. The deterministic dynamics are governed by the system

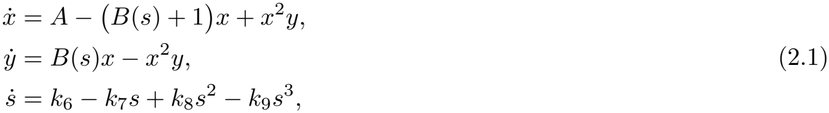

where

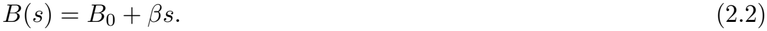

The (*x, y*) subsystem is a Brusselator oscillator [11], while the scalar dynamics of controller *s* have the structure of the Schlögl model [12]. The coupling arises through the catalytic conversion of *X* into *Y* by species *S*. Since the evolution of *s* is independent of *x* and *y*, system (2.1) has a skew-product structure over the autonomous scalar controller dynamics.

In this work, we consider the parameter values *A* = 1.5, *B*_0_ = 3.25, *β* = 0.5, and (*k*_6_, *k*_7_, *k*_8_, *k*_9_) = (0.27, 0.51, 0.29, 0.05). All concentrations, rate constants, and times are dimensionless. In particular, the coupling function and the controller vector field reduce to

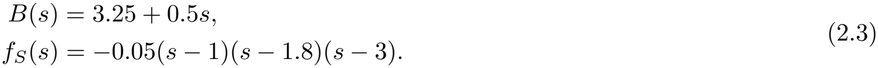

#### Positivity and global existence

Let *z* = (*x, y, s*)^T^ and denote the vector field in (2.1) by *f* = (*f*_*X*_, *f*_*Y*_, *f*_*S*_)^T^. The vector field is polynomial and quasi-positive on 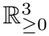, since

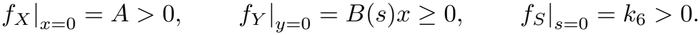

Consequently, the nonnegative orthant is forward invariant. Moreover, since *f*_*S*_(*s*) *<* 0 for *s >* 3, 0 ≤ *s*(*t*) ≤ max{*s*(0), 3}. Adding the first two equations of (2.1) yields

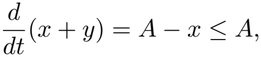

and hence *x*(*t*) + *y*(*t*) ≤ *x*(0) + *y*(0) + *At*. These estimates preclude finite-time blow-up and establish global existence for all nonnegative initial conditions. A uniform-in-time bound is established in Proposition 1.

#### Bistability of the controller

The scalar controller dynamics admit three equilibria, *s*_1_ = 1, *s*_u_ = 1.8, *s*_2_ = 3, with

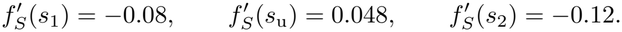

Thus, *s*_1_ and *s*_2_ are asymptotically stable, whereas *s*_u_ is unstable and separates their basins of attraction. In particular,

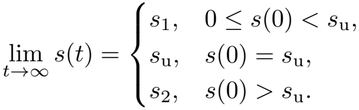

The corresponding linearized relaxation times at the stable equilibria are

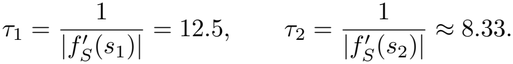

For each controller equilibrium *s*_*_ ∈ {*s*_1_, *s*_u_, *s*_2_}, the plane

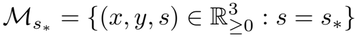

is invariant under the flow of (2.1).

#### Equilibria and linear stability

For a fixed controller concentration *s*_*_, the planar Brusselator has a unique equilibrium

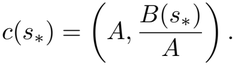

The Jacobian evaluated at this equilibrium is

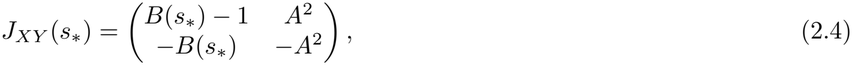

with

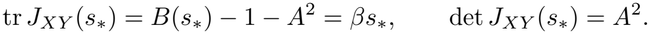

The choice *B*_0_ = 1 + *A*^2^ places the Hopf bifurcation of the frozen planar subsystem at *s*_*_ = 0. Its equilibrium is unstable for every *s*_*_ *>* 0. In particular, for 0 *< s*_*_ *<* 2*A/β*, the eigenvalues form a complex conjugate pair,

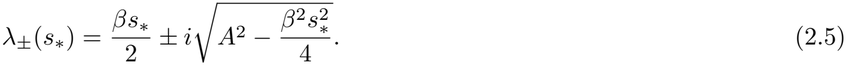

The full system (2.1) therefore admits exactly three equilibria,

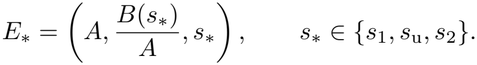

By the skew-product structure, the spectrum of the full Jacobian at *E*_*_ is 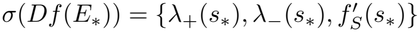. It follows that *E*_1_ and *E*_2_ are saddle-foci with one-dimensional stable manifolds, whereas *E*_u_ is a source. In particular, the deterministic system has no asymptotically stable equilibrium. The oscillatory dynamics associated with the invariant planes 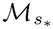 are characterized in Section 2.3.

### 2.2 Stochastic Reaction Network and Deterministic Limit

We consider a stochastic mass-action formulation of the deterministic system (2.1) on a reaction volume *V >* 0. Let

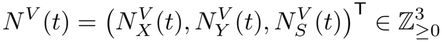

denote the molecular population vector, and let

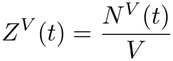

denote the corresponding concentration process. The reaction network consists of nine elementary reactions, with stoichiometric change vectors *ν*_*j*_ and stochastic propensities *a*_*j*_(*n*; *V* ) specified in Table 1. Here, *n* = (*n*_*X*_, *n*_*Y*_, *n*_*S*_)^T^ denotes a realization of the molecular population vector. The propensities are defined according to stochastic mass-action kinetics using the falling factorial convention

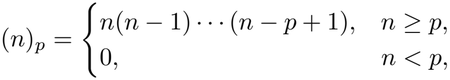

with combinatorial factors absorbed into the reaction rate constants. The macroscopic rate constants *k*_*j*_ are related to the parameters of the deterministic model through *A* = *k*_1_, *B*_0_ = *k*_3_, *β* = *k*_4_, *k*_2_ = *k*_5_ = 1, with *k*_6_, …, *k*_9_ corresponding directly to the coefficients of the controller vector field *f*_*S*_.

**Table 1.**
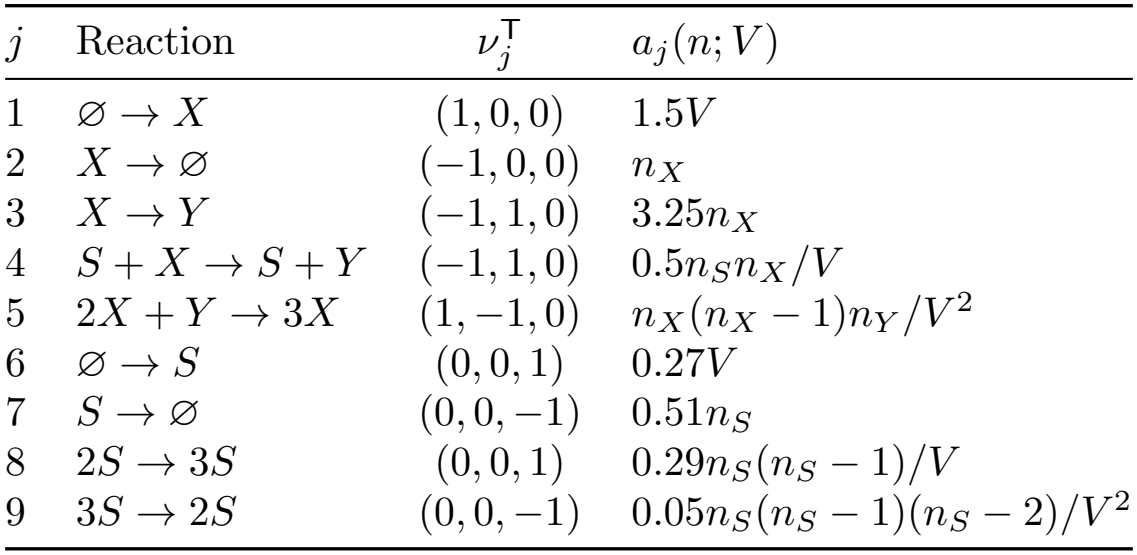
Reaction network, stoichiometric change vectors, and stochastic mass-action propensities. The components of *ν*_*j*_ are ordered according to the species (*X, Y, S*).

| *j* | Reaction | *ν*<sub>*j*</sub><sup>⊤</sup> | *a*<sub>*j*</sub>(*n*; *V*) |
|---|---|---|---|
| 1 | ∅ → *X* | (1, 0, 0) | 1.5*V* |
| 2 | *X* → ∅ | (−1, 0, 0) | *n*<sub>*X*</sub> |
| 3 | *X* → *Y* | (−1, 1, 0) | 3.25*n*<sub>*X*</sub> |
| 4 | *S* + *X* → *S* + *Y* | (−1, 1, 0) | 0.5*n*<sub>*S*</sub>*n*<sub>*X*</sub>/*V* |
| 5 | 2*X* + *Y* → 3*X* | (1, −1, 0) | *n*<sub>*X*</sub>(*n*<sub>*X*</sub> − 1)*n*<sub>*Y*</sub>/*V*<sup>2</sup> |
| 6 | ∅ → *S* | (0, 0, 1) | 0.27*V* |
| 7 | *S* → ∅ | (0, 0, −1) | 0.51*n*<sub>*S*</sub> |
| 8 | 2*S* → 3*S* | (0, 0, 1) | 0.29*n*<sub>*S*</sub>(*n*<sub>*S*</sub> − 1)/*V* |
| 9 | 3*S* → 2*S* | (0, 0, −1) | 0.05*n*<sub>*S*</sub>(*n*<sub>*S*</sub> − 1)(*n*<sub>*S*</sub> − 2)/*V*<sup>2</sup> |

The reaction network preserves the unidirectional coupling structure of the deterministic system. In particular, reactions 6–9 govern the evolution of 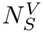, with propensities depending exclusively on 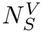. Reaction 4 couples the controller to the oscillator without modifying the molecular population of *S*. Consequently, the marginal process 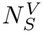 is an autonomous birth–death process, whose stochastic dynamics are characterized in Section 3.

#### Markov jump process

The molecular population process *N*^*V*^ is a continuous-time Markov chain on 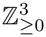 with infinitesimal generator

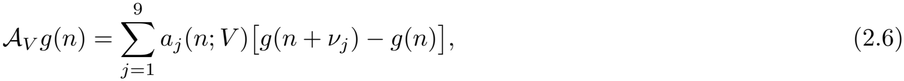

for bounded test functions *g*, where the sum is restricted to reactions with positive propensity at *n*. Nonexplosion of the process is established in Section 3. The concentration process admits the random time-change representation

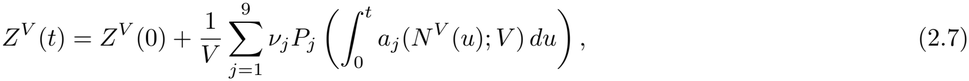

Where 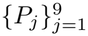 are independent unit-rate Poisson processes. Sample paths of the Markov jump process are generated using Gillespie’s direct stochastic simulation algorithm [15, 24].

#### Deterministic large-volume limit

Define the macroscopic reaction rate vector

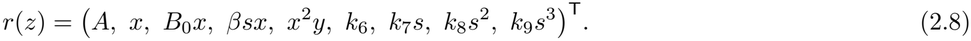

and the stoichiometric matrix N = (*ν*_1_ · · · *ν*_9_) ∈ ℝ^3×9^. The stochastic propensities satisfy the asymptotic density-dependence condition

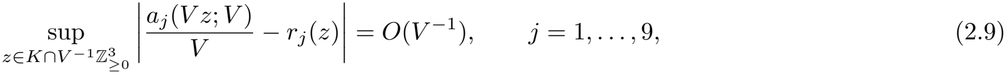

for every compact set 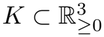. The associated macroscopic vector field is

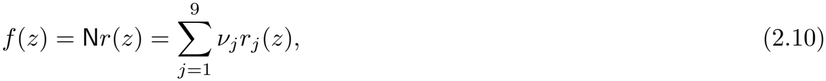

which recovers the deterministic system (2.1).

By the global existence of solutions established in Section 2.1, the density-dependent law of large numbers [13–15] yields

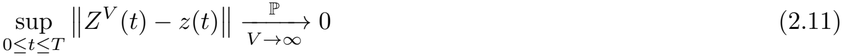

for every fixed *T >* 0, provided that *Z*^*V*^ (0) → *z*(0) in probability, where *z*(*t*) is the solution of (2.1) with initial condition *z*(0).

The convergence in (2.11) is restricted to fixed finite time intervals and does not characterize rare transitions between attracting states on volume-dependent time scales. Moreover, distinct reaction networks may induce the same macroscopic vector field while exhibiting different finite-volume stochastic dynamics. The stochastic analysis developed below therefore pertains specifically to the reaction network defined in Table 1.

The finite-volume drift and covariance structure of the concentration process is given in Appendix A.

### 2.3 Periodic Orbits and Orbital Stability

The skew-product structure of (2.1) reduces the characterization of its periodic orbits to the dynamics of the planar Brusselator on the invariant planes 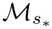, where *s*_*_ ∈ {*s*_1_, *s*_u_, *s*_2_}. The existence and stability of these orbits are characterized in the following proposition.

#### Proposition 1

(**Periodic orbits and Floquet multipliers**)

*Consider system* (2.1) *on* 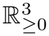.

a. *Every forward trajectory is bounded*.
b. *The system admits exactly three nonconstant periodic orbits, denoted by* Γ_1_, Γ_u_, *and* Γ_2_, *of the form*

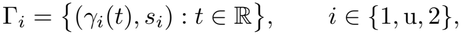
c. *where γ*_*i*_ *is the unique limit cycle of the planar Brusselator with B* = *B*(*s*_*i*_).
d. *Let* Γ_*i*_ *have minimal period P*_*i*_, *with γ*_*i*_(*t*) = (*x*_*i*_(*t*), *y*_*i*_(*t*))^T^. *Its Floquet multipliers are* 1,

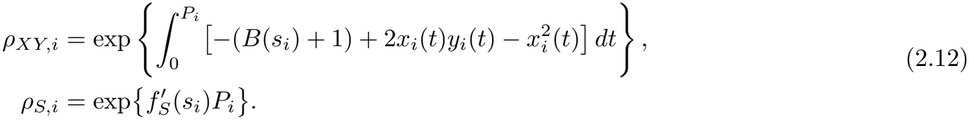

*In particular*, Γ_u_ *is unstable in the transverse direction to* 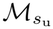, *whereas* Γ_1_ *and* Γ_2_ *are hyperbolic and orbitally asymptotically stable whenever their corresponding planar multipliers satisfy ρ*_*XY,i*_ *<* 1.

The proof of Proposition 1 is given in Appendix B.

#### Numerical characterization

The periods, Floquet multipliers, and concentration ranges of the three periodic orbits are reported in Table 2. The periods were computed from successive upward crossings of the Poincaré section [25]

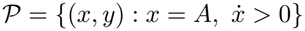

after integrating the corresponding planar system to *t* = 400. All numerical computations were performed in Python using the DOP853 solver implemented in SciPy, with relative and absolute tolerances of 10^−13^ and 10^−15^, respectively.

**Table 2.** Numerical characterization of the periodic orbits of (2.1). Here, *P*_*i*_ denotes the minimal period, *ρ*_*XY,i*_ and *ρ*_*S,i*_ are the nontrivial Floquet multipliers, and the concentration ranges are evaluated over one period.

| Orbit | *s<sub>i</sub>* | *P<sub>i</sub>* | *ρ<sub>XY,i</sub>* | *ρ<sub>S,i</sub>* | *x* range | *y* range | Stability |
|---|---|---|---|---|---|---|---|
| Γ<sub>1</sub> | 1 | 4.671822098 | 0.04164963 | 0.68815184 | [0.754, 3.328] | [1.181, 4.036] | Stable |
| Γ<sub>u</sub> | 1.8 | 5.186159119 | 3.144524 × 10<sup>−4</sup> | 1.28265948 | [0.553, 4.515] | [0.958, 5.160] | Saddle |
| Γ<sub>2</sub> | 3 | 5.825620341 | 3.785693 × 10<sup>−8</sup> | 0.49704514 | [0.400, 5.975] | [0.821, 6.556] | Stable |

Both nontrivial Floquet multipliers of Γ_1_ and Γ_2_ lie strictly inside the unit circle. By Proposition 1(c), these orbits are hyperbolic and orbitally asymptotically stable. The intermediate orbit Γ_u_ satisfies *ρ*_*XY*,u_ *<* 1 *< ρ*_*S*,u_ and is therefore a hyperbolic saddle cycle, attracting within its invariant plane and repelling in the transverse direction.

As illustrated in Figure 1, the attracting periodic orbits differ in both their periods and concentration amplitudes. In particular, Γ_2_ exhibits larger concentration excursions and a longer period than Γ_1_. These two orbits constitute the deterministic reference states for the stochastic switching analysis developed in Section 4.

**Figure 1:**
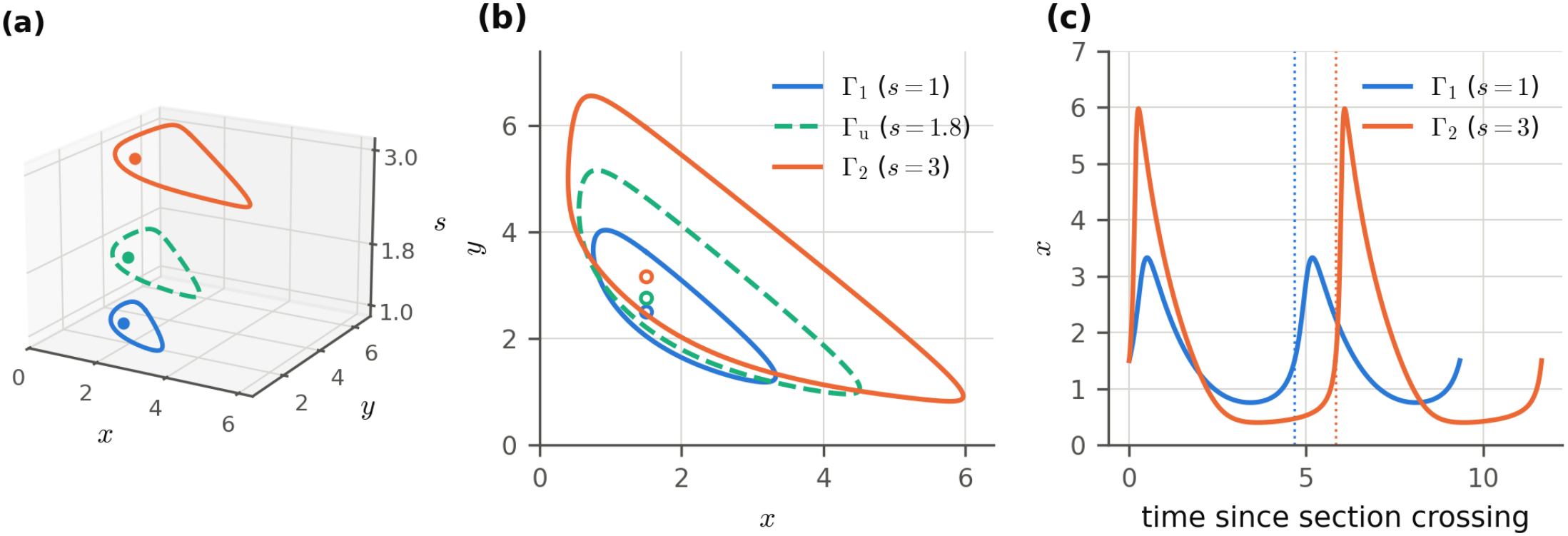
Deterministic periodic orbits of system (2.1). (a) Three-dimensional representation of the periodic orbits Γ_1_, Γ_u_, and Γ_2_ on the invariant planes corresponding to the controller equilibria *s*_1_ = 1, *s*_u_ = 1.8, and *s*_2_ = 3, respectively. The orbits Γ_1_ and Γ_2_ are orbitally asymptotically stable, whereas Γ_u_ (dashed) is a saddle cycle, attracting within its invariant plane and repelling in the transverse direction. (b) Projections of the three periodic orbits onto the (*x, y*) plane, illustrating the increase in concentration excursions with the controller concentration. Open circles indicate the corresponding unstable planar equilibria. (c) Time series of *x*(*t*) over two periods of the attracting orbits Γ_1_ and Γ_2_, initialized at the Poincaré section 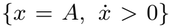. The larger oscillation amplitude and longer period of Γ_2_ distinguish the two attracting oscillatory regimes, which serve as deterministic reference states for the stochastic switching analysis.

#### Characteristic time scales

The linearized relaxation time of the controller near a stable equilibrium *s*_*i*_ is

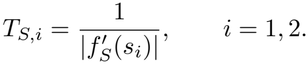

Comparison with the corresponding oscillation periods yields

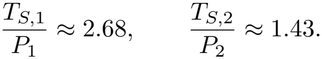

Thus, the local deterministic controller relaxation times and the oscillation periods are of comparable orders of magnitude, and the system does not exhibit a strong separation between these time scales. The subsequent analysis does not rely on a deterministic slow–fast approximation.

## 3 Exact Stochastic Analysis of the Autonomous Controller

The deterministic analysis in Section 2 establishes two attracting periodic orbits associated with the stable controller equilibria *s*_1_ and *s*_2_. At finite reaction volumes, intrinsic fluctuations in the controller population induce transitions between the corresponding deterministic basins of attraction. The unidirectional coupling of the reaction network implies that the molecular population of species *S* evolves as an autonomous birth–death process, independently of the oscillator state. This structure permits an exact characterization of the stationary distribution and first-passage statistics of the controller through classical birth–death theory [26].

We further characterize the large-volume asymptotics of the passage times using the associated quasi-potential [16, 17]. The resulting exponential scaling laws reveal an asymmetry between the two transition directions and a reversal of their relative persistence as the system volume increases. These exact finite-volume and asymptotic results provide a quantitative reference for distinguishing stochastic controller transitions from confirmed transitions between oscillatory regimes.

### 3.1 Generator, nonexplosion, and stationary distribution

The unidirectional coupling of the reaction network in Table 1 implies that the projection 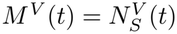 is an autonomous continuous-time Markov chain on ℤ_≥0_. In particular, reactions 6 and 8 increase the controller population by one molecule, whereas reactions 7 and 9 decrease it by one molecule. For a fixed reaction volume *V >* 0, the corresponding birth and death rates are

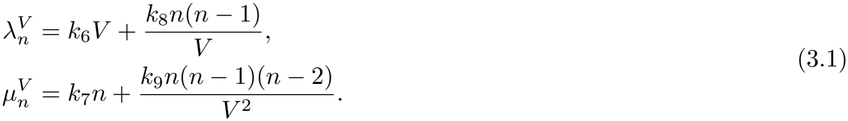

Since 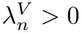 for all *n* ≥ 0, 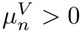 for all *n* ≥ 1, and 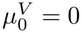, the chain is irreducible on ℤ_≥0_.

Suppressing the superscript *V* on the transition rates when no ambiguity arises, the infinitesimal generator of the controller process is

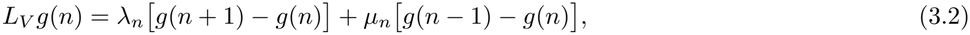

where the second term is omitted at *n* = 0. The resulting birth–death process describes the exact finite-volume dynamics of the controller independently of the oscillator populations.

#### Nonexplosion

The nonexplosion argument for the full reaction network and its autonomous controller is given in Appendix C.

#### Stationary distribution

For the birth–death process with generator (3.2), define the stationary weights

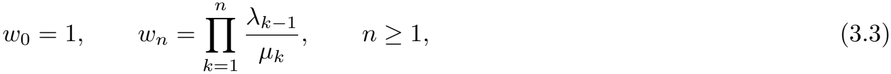

and the normalizing constant

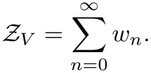

For fixed *V >* 0, the asymptotic behavior of the transition rates gives

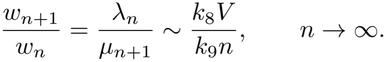

It follows from the ratio test that *Ƶ*_*V*_ *<* ∞ and, more generally,

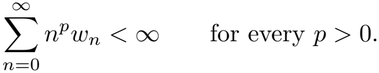

The normalized distribution

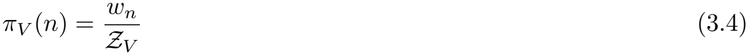

therefore has finite moments of all positive orders. By construction, it satisfies the detailed balance equations

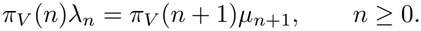

Consequently, *π*_*V*_ is a reversible stationary distribution of the controller process. Since the chain is irreducible and nonexplosive, it is positive recurrent and *π*_*V*_ is its unique stationary distribution [26, Section 3.5]. These conclusions hold for every fixed *V >* 0.

#### Controller regions

The deterministic controller equilibria *s*_1_ and *s*_2_ lie on opposite sides of the unstable equilibrium *s*_u_. To characterize stochastic transitions between neighborhoods of the two stable equilibria, we introduce concentration thresholds *s*_L_ = 1.4, *s*_H_ = 2.6, satisfying *s*_1_ *< s*_L_ *< s*_u_ *< s*_H_ *< s*_2_. The corresponding regions in the molecular population space are

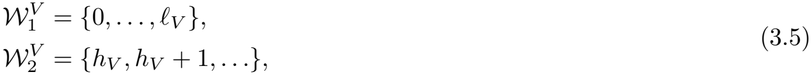

where *ℓ*_*V*_ = ⌊*V s*_L_⌋, *h*_*V*_ = ⌈*V s*_H_⌉. Their stationary probabilities are

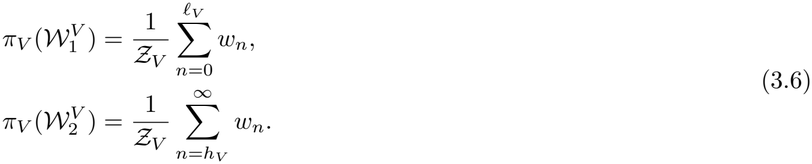

The separation between these regions distinguishes passages between the two controller regimes from fluctuations near the deterministic basin boundary. The stationary probabilities in (3.6) characterize the controller population, rather than the occupancies of the confirmed oscillatory states introduced in Section 4. These regions provide the target sets for the first-passage analysis developed below.

### 3.2 Exact Mean First-Passage Times Between Controller Regions

While the stationary distribution (3.4) characterizes the long-term probability of the controller occupying each region, the transition time scales are determined by the corresponding first-passage statistics. For the autonomous birth–death process *M*^*V*^, these statistics can be characterized directly in terms of the stationary weights defined in (3.3) using classical birth–death theory [16, 26].

For a set *D* ⊆ ℤ_≥0_, define the first-passage time

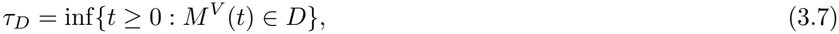

and let 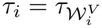, *i* = 1, 2, where 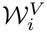 are the controller regions defined in (3.5). Since the birth–death process has unit jump sizes, *τ*_2_ coincides with the first hitting time of *h*_*V*_ for initial states *n < h*_*V*_, whereas *τ*_1_ coincides with the first hitting time of *ℓ*_*V*_ for initial states *n > ℓ*_*V*_ .

#### Proposition 2

(**Mean first-passage times)**

*For every fixed V >* 0, *the mean first-passage times to the controller regions satisfy*

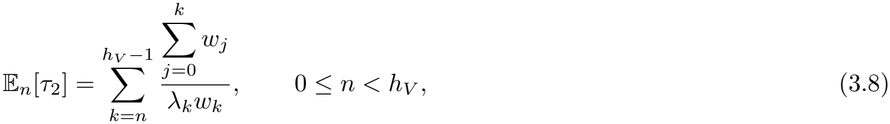

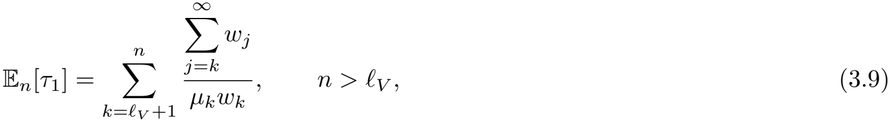

*where* E_*n*_ *denotes expectation conditional on M*^*V*^ (0) = *n. Both expectations are finite and satisfy* E_*n*_[*τ*_*i*_] = 0 *for* 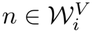.

The proof of Proposition 2, including the vanishing tail-flux condition for downward passage, is given in Appendix D.

The exact expressions (3.8)–(3.9) provide the starting point for the large-volume asymptotic analysis developed in the following subsection.

### 3.3 Large-Volume Asymptotics and Stochastic State Preference

The exact first-passage expressions (3.8)–(3.9) provide a basis for characterizing the dependence of controller switching on the reaction volume. Although both controller equilibria are deterministically stable, their relative stochastic persistence is governed by the structure of the stationary distribution and the associated transition barriers.

Define the macroscopic birth and death rates

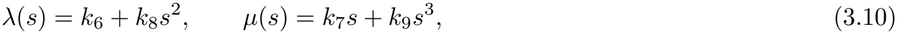

so that the deterministic controller vector field satisfies *f*_*S*_(*s*) = *λ*(*s*)−*µ*(*s*). The associated birth–death quasi-potential [16,17] is defined by

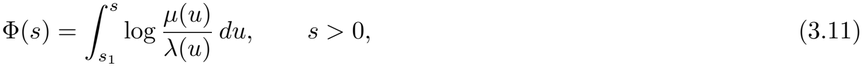

with its continuous extension to *s* = 0. This extension is well defined because the logarithmic singularity of the integrand at the origin is integrable.

Since

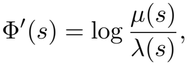

the sign of Φ^′^ is opposite to that of *f*_*S*_. Consequently, Φ is decreasing on (0, *s*_1_) and (*s*_u_, *s*_2_) and increasing on (*s*_1_, *s*_u_) and (*s*_2_, ∞). The stable controller equilibria *s*_1_ and *s*_2_ therefore correspond to local minima of Φ, whereas the unstable equilibrium *s*_u_ corresponds to a local maximum. Moreover, Φ(*s*) → ∞ as *s* → ∞.

The quasi-potential barriers associated with transitions between the two controller regions are

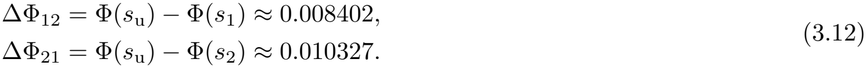

Numerical quadrature further yields

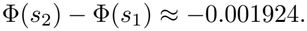

Thus, *s*_2_ is the unique global minimizer of the quasi-potential, and the barrier associated with the transition from the high controller state to the low controller state is larger than that associated with the reverse transition.

Figure 2 illustrates the relationship between the deterministic controller dynamics, the quasi-potential landscape, and the finite-volume stationary distributions.

**Figure 2:**
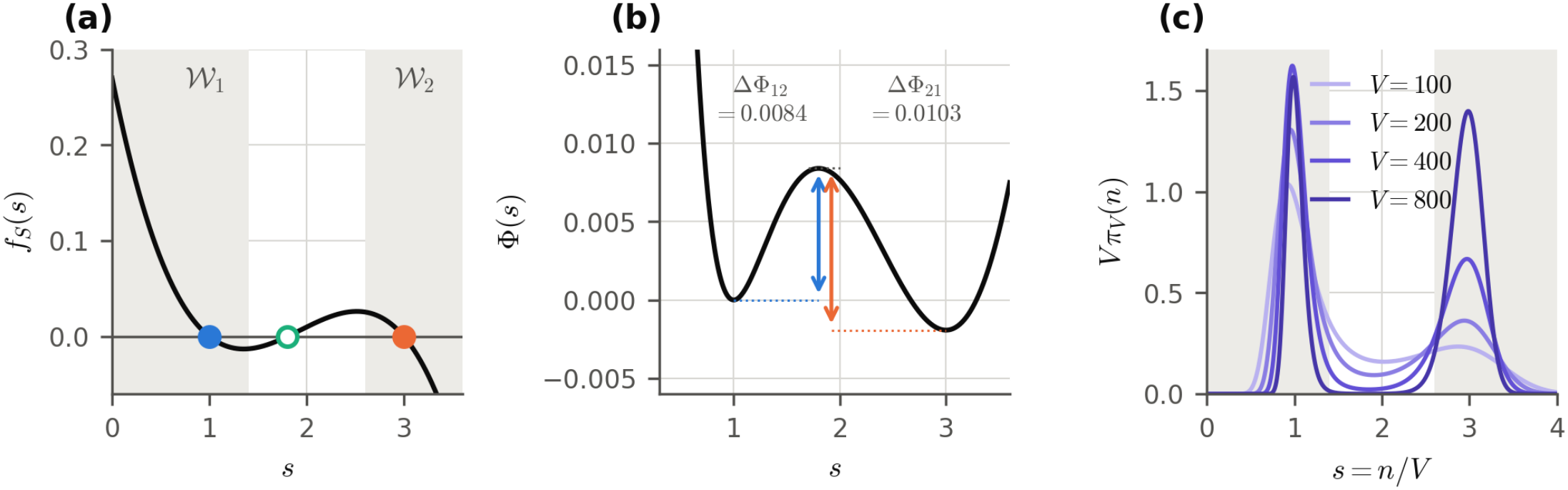
Deterministic and stochastic structure of the autonomous chemical controller. (a) Controller drift *f*_*S*_ (*s*) with stable equilibria *s*_1_ = 1 and *s*_2_ = 3 (filled circles) and unstable equilibrium *s*_u_ = 1.8 (open circle). Shaded regions indicate the controller regions *s* ≤ *s*_L_ = 1.4 and *s* ≥ *s*_H_ = 2.6, which lie on opposite sides of the deterministic basin boundary. (b) Quasi-potential Φ defined in (3.11), with transition barriers ΔΦ_12_ and ΔΦ_21_. The deeper minimum at *s*_2_ determines the asymptotically preferred controller state. (c) Exact stationary distributions (3.4), represented by *V π*_*V*_ (*n*) on the concentration lattice *s* = *n/V*, for *V* = 100, 200, 400, and 800. Increasing the reaction volume concentrates the stationary probability near the stable equilibria, with an increasing preference for the high controller region at sufficiently large volumes.

The following proposition establishes the leading-order exponential scaling of the mean first-passage times and the stationary probability ratio directly from the exact birth–death formulas.

#### Proposition 3

(**Large-volume asymptotics)**

*Let n*_*V*_ ∈ ℤ_≥0_ *be a sequence of initial molecular populations satisfying n*_*V*_ */V* → *s*_0_ *as V* → ∞.

a. *If* 0 ≤ *s*_0_ *< s*_u_, *then*

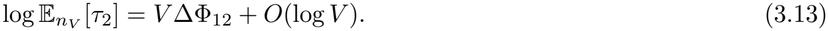
b. *If s*_0_ *> s*_u_, *then*

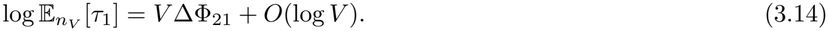
c. *The stationary probabilities of the two controller regions satisfy*

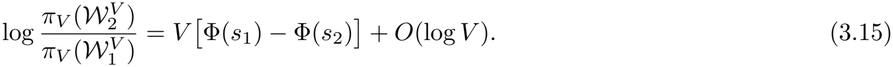

*Moreover*,

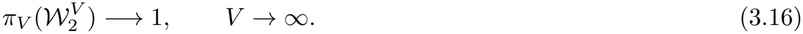

The proof of Proposition 3 is given in Appendix E.

Proposition 3 identifies the quasi-potential barriers as the leading exponential rates of the controller first-passage times. In particular, for initial populations satisfying *n*_*i,V*_ */V* → *s*_*i*_, *i* = 1, 2,

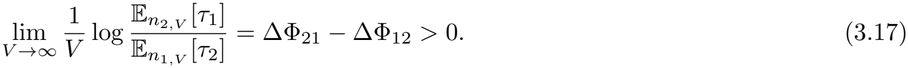

Thus, the high controller state is asymptotically more persistent, both in terms of its mean exit time to the opposite controller region and its stationary probability.

The logarithmic remainder in the first-passage asymptotics does not determine the multiplicative prefactors, which can substantially influence the transition times at moderate reaction volumes. For example, at 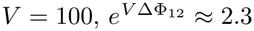, whereas the exact mean first-passage time from *n* = 100 is E_100_[*τ*_2_] ≈ 355.1. Sharper asymptotic approximations, including explicit prefactors, can be obtained using Laplace and WKB methods for birth–death processes [16, 17].

The exact finite-volume calculations presented in Section 3.4 reveal a reversal of stochastic state preference: at the simulated volumes, the low controller region has greater stationary probability and the mean passage from the high region to the low region is shorter, despite the larger quasi-potential barrier associated with this transition. These observations highlight the distinction between finite-volume switching statistics and their leading-order large-volume behavior.

### 3.4 Finite-Volume Switching Statistics and Computational Benchmarks

The asymptotic results of Proposition 3 characterize the leading exponential dependence of controller switching on the reaction volume. To quantify the transition statistics at finite volumes and establish a reference for the full-network stochastic simulations, we evaluate the stationary probabilities and mean first-passage times directly from the exact birth–death formulas.

#### Finite-volume switching statistics

We consider initial controller populations *n*_1_ = *V s*_1_ = *V* and *n*_2_ = *V s*_2_ = 3*V*, corresponding to the stable equilibria of the deterministic controller, for the integer volumes considered below. Table 3 reports the stationary probabilities of the controller regions and the mean first-passage times to the opposite regions, computed from (3.3), (3.6), and (3.8)–(3.9). The first-passage statistics are conditional on the specified initial populations and therefore differ, in general, from those obtained under other initial distributions.

**Table 3.**
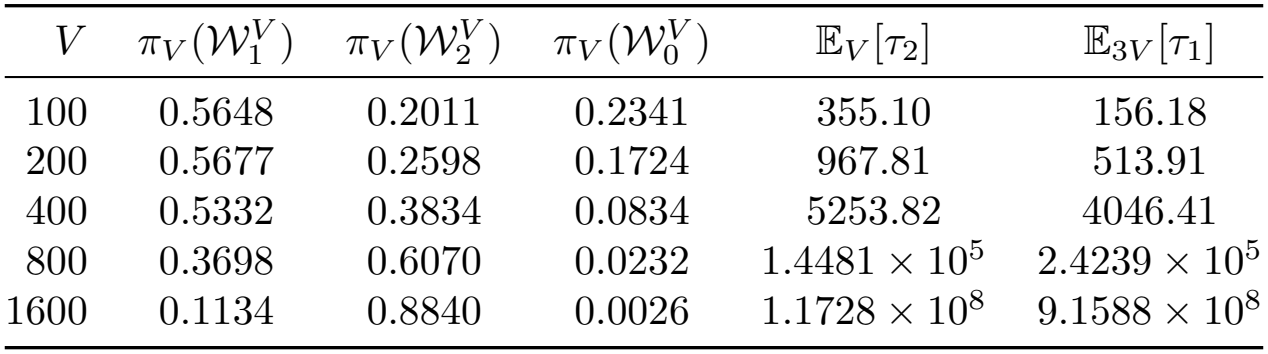
Finite-volume stationary probabilities and mean first-passage times of the autonomous controller. The stationary probabilities correspond to the low controller region 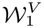, the high controller region 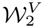, and the intermediate region 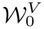. The mean first-passage times are evaluated from the deterministic controller equilibria, with initial populations *n*_1_ = *V* and *n*_2_ = 3*V* . The volumes *V* = 100, 200, and 400 correspond to the full-network stochastic simulations, whereas *V* = 800 and 1600 illustrate the reversal of stochastic state preference predicted by Proposition 3.

| *V* | *π<sub>V</sub>*(𝒲<sub>1</sub><sup>*V*</sup>) | *π<sub>V</sub>*(𝒲<sub>2</sub><sup>*V*</sup>) | *π<sub>V</sub>*(𝒲<sub>0</sub><sup>*V*</sup>) | 𝔼<sub>*V*</sub>[*τ*<sub>2</sub>] | 𝔼<sub>3*V*</sub>[*τ*<sub>1</sub>] |
|---|---|---|---|---|---|
| 100 | 0.5648 | 0.2011 | 0.2341 | 355.10 | 156.18 |
| 200 | 0.5677 | 0.2598 | 0.1724 | 967.81 | 513.91 |
| 400 | 0.5332 | 0.3834 | 0.0834 | 5253.82 | 4046.41 |
| 800 | 0.3698 | 0.6070 | 0.0232 | 1.4481 × 10<sup>5</sup> | 2.4239 × 10<sup>5</sup> |
| 1600 | 0.1134 | 0.8840 | 0.0026 | 1.1728 × 10<sup>8</sup> | 9.1588 × 10<sup>8</sup> |

The stationary distribution is bimodal at all volumes reported in Table 3. At *V* = 100, the modes occur at concentrations *s* = 0.92 and *s* = 2.87 and approach the deterministic equilibria *s*_1_ and *s*_2_ as *V* increases. The stationary probability of the intermediate region decreases with volume, reflecting the increasing concentration of probability around the two stable controller equilibria.

At *V* = 100, 200, and 400, the low controller region has greater stationary probability and a longer mean first-passage time to the opposite region. Both orderings are reversed at sufficiently large volumes, consistently with Proposition 3. Evaluation at consecutive integer volumes identifies a reversal of the mean first-passage time ordering between *V* = 535 and 536, and a reversal of the stationary probability ordering between *V* = 555 and 556. The distinct crossover intervals reflect the differences between stationary region probabilities and first-passage statistics conditioned on prescribed initial populations.

To quantify convergence toward the exponential scaling laws, define

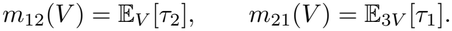

The normalized logarithmic passage times

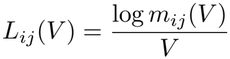

converge to the corresponding quasi-potential barriers ΔΦ_*ij*_ as *V* → ∞. A complementary estimate of the exponential growth rate is given by

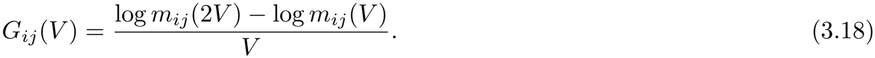

For *V* = 400, the resulting estimates are

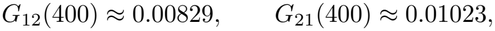

in close agreement with the theoretical barriers (3.12).

Figure 3 summarizes the volume dependence of the mean first-passage times, their normalized logarithms, and the stationary region probabilities.

**Figure 3:**
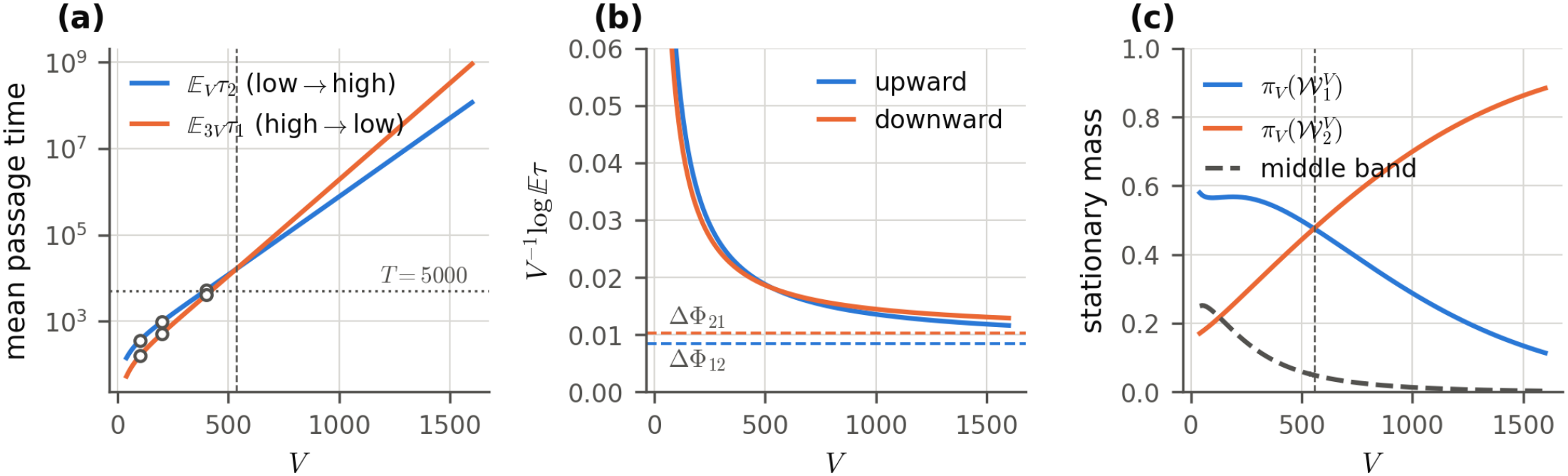
Volume dependence of the stochastic switching statistics of the autonomous controller. (a) Mean first-passage times E_*V*_ [*τ*_2_] and E_3*V*_ [*τ*_1_] computed from the exact birth–death formulas. Open circles indicate the volumes used in the full-network stochastic simulations. The vertical dashed line marks the reversal of the passage-time ordering between *V* = 535 and 536, and the horizontal dotted line denotes the simulation horizon *T* = 5000. (b) Normalized logarithmic mean first-passage times *V* ^*−*1^ log *m*_*ij*_ (*V* ), illustrating their convergence toward the quasi-potential barriers ΔΦ_12_ and ΔΦ_21_ (horizontal dashed lines), as established in Proposition 3. (c) Stationary probabilities of the low, high, and intermediate controller regions. The reversal of the stationary probability ordering between *V* = 555 and 556 is indicated by the vertical dashed line. Although the two measures of stochastic state preference reverse at distinct volumes, both favor the high controller state in the large-volume regime.

At *V* = 400, both mean first-passage times are comparable to the observation horizon *T* = 5000. Consequently, a substantial proportion of the stochastic trajectories are expected to remain without passage to the opposite controller region within the observation window. This motivates the use of first-passage distributions, rather than completed passage times alone, for comparison with the full-network simulations.

The numerical evaluation of the exact formulas, including the truncation error estimates and backward-equation checks, is described in Appendix F.

#### First-passage distributions

The exact birth–death representation also permits characterization of the full first-passage distribution. For a target set *D* ⊆ ℤ_≥0_, let *Q*_*D*_ denote the subgenerator obtained by restricting *L*_*V*_ to the complement of *D* while retaining the original diagonal entries. The corresponding killed transition semigroup is

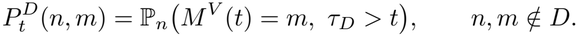

The survival probability of the first-passage time is therefore

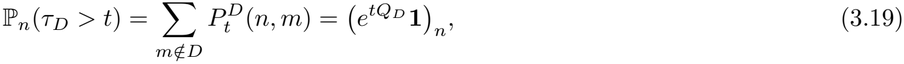

where **1** denotes the constant vector on the complement of *D*. The cumulative distribution function and the restricted mean first-passage time over a finite observation horizon *T* are consequently given by

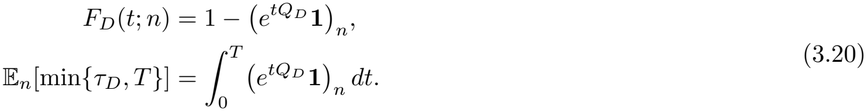

For upward passage to 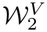, the killed generator is finite-dimensional. For downward passage to 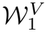, (3.19) is interpreted in terms of the minimal killed semigroup on an infinite state space, and its numerical evaluation requires an upper truncation.

The spectral evaluation and upper-cutoff convergence checks are described in Appendix F.

#### Validation of the full-network simulations

The comparison of the simulated raw first-passage distributions with the exact controller law is presented in Appendix F.3, Figure F.1, and Table F.1.

Together, the stationary probabilities, mean first-passage times, and first-passage distributions establish a quantitative reference for the stochastic controller dynamics. The relationship between these controller-level statistics and confirmed transitions between oscillatory regimes is examined in the following subsection.

### 3.5 Relation to Confirmed Oscillatory Switching

The autonomous structure of the controller permits an exact characterization of passages between the regions 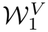 and 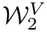. However, a passage into the opposite controller region does not necessarily constitute a transition between the corresponding oscillatory regimes. Such a transition requires a sustained visit to the target region together with a rotational response of the oscillator. The confirmation criteria introduced in Section 4 therefore depend on both the controller trajectory and the oscillator dynamics, as well as the history accumulated during each visit.

Although the exact birth–death formulas do not determine the statistics of confirmed oscillatory switching, they provide pathwise bounds on the number of confirmed transitions and the corresponding first-qualification times.

#### Proposition 4

(**Bounds on confirmed oscillatory switching)**

*Let* 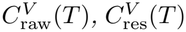, *and* 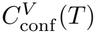 *denote the numbers of raw controller alternations, residence-only transitions, and confirmed oscillatory transitions, respectively, over the observation interval* [0, *T* ]. *Under a common initial branch assignment, the pathwise inequalities*

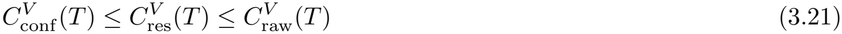

*hold for every T* ≥ 0.

*Let σ*_*j*_ *denote the first confirmed qualification time of the target region* 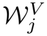, *with σ*_*j*_ = ∞ *if qualification never occurs. For an initial condition outside* 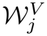 *and with no previously accumulated qualification history*,

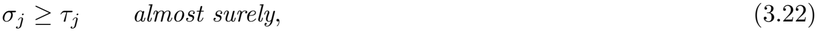

*where τ*_*j*_ *is the first-passage time to* 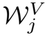 *defined in* (3.7). *Consequently*,

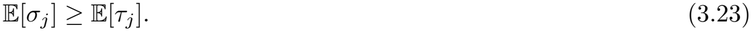

*Furthermore, for initial controller populations satisfying n*_*V*_ */V* → *s*_*i*_ *as V* → ∞, *the first-qualification times satisfy*

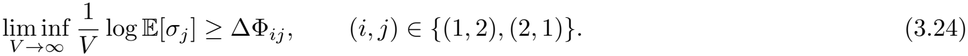

*Proof*. Every visit satisfying both confirmation criteria also satisfies the residence requirement, and every residence-qualified visit is a controller visit. Consequently, the sequences of region labels associated with residence-qualified and confirmed visits are obtained by successive deletions from the sequence of raw controller visits. For a sequence of two region labels, deleting elements cannot increase the number of alternations between the labels. Under the common initial branch assignment, this establishes (3.21).

Qualification of the target region 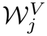 requires a preceding entry into that region. Therefore, the first qualification cannot occur before the first raw entry, which gives (3.22). Taking expectations establishes (3.23), with the inequality understood in the extended sense if E[*σ*_*j*_] = ∞.

By Proposition 3, for *n*_*V*_ */V* → *s*_*i*_,

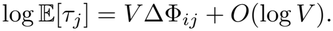

Combining this asymptotic estimate with (3.23) yields

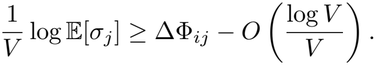

Taking the lower limit as *V* → ∞ establishes (3.24).

Proposition 4 establishes that the quasi-potential barriers of the autonomous controller provide lower bounds on the exponential time scales of confirmed oscillatory switching. A matching upper bound would require additional estimates on the probability of qualification following entry into the target region, together with the time scales associated with unsuccessful visits and subsequent return attempts. In particular, the qualification mechanism must be shown not to introduce an additional exponential time scale. Whether confirmed oscillatory switching inherits the leading exponential rates of controller passage established in Proposition 3 remains an open question for the present system.

For trajectories with finite first-qualification times, we define the qualification delay associated with a transition from branch *i* to branch *j* by

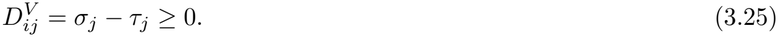

This quantity measures the additional time between the first raw controller entry into the target region and its first confirmed qualification. It includes both the time required to satisfy the confirmation criteria during the successful visit and, when earlier visits fail to qualify, the time associated with unsuccessful visits and intervening excursions. The qualification delay therefore reflects the combined effects of controller persistence and oscillator response, rather than the oscillator response time alone.

The stationary probabilities of the controller regions, raw first-passage statistics, and confirmed switching statistics thus characterize distinct aspects of the coupled stochastic dynamics. In particular, the autonomy and Markov property of the controller do not imply a Markov description of the confirmed-state process, whose evolution also depends on the oscillator state and the history of controller visits.

The exact controller statistics established in this section provide a quantitative reference for assessing the effects of the residence and rotation requirements. The following section introduces these confirmation criteria and the computational framework used to characterize stochastic transitions between the oscillatory regimes.

## 4 Simulation, state confirmation, and statistical methods

The exact controller analysis in Section 3 establishes the first-passage statistics of the autonomous birth–death process and provides bounds on the time scales of confirmed oscillatory switching. Characterization of the latter requires consideration of the joint stochastic dynamics of the controller and oscillator populations. We therefore simulate the full reaction network and introduce an operational definition of oscillatory switching based on sustained controller residence and the rotational response of the oscillator. The resulting transition statistics are compared with the exact controller benchmarks.

### 4.1 Stochastic simulation and ensemble design

Realizations of the stochastic reaction network are generated using Gillespie’s direct stochastic simulation algorithm (SSA) [24]. For a molecular population vector *n*, define the total reaction propensity

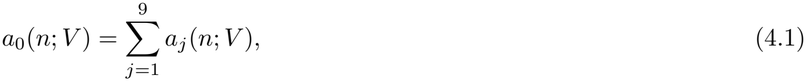

where the individual propensities are specified in Table 1. Conditional on the current state *n*, the waiting time Δ*t* until the next reaction and the reaction index *J* satisfy

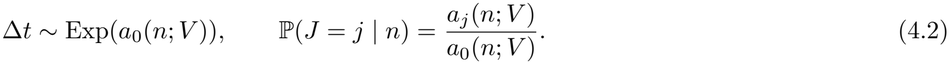

The molecular population is subsequently updated according to

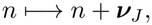

where ***ν***_*J*_ is the corresponding stoichiometric vector. The resulting trajectories sample the continuous-time Markov chain without time discretization or *τ* -leaping approximations.

We consider reaction volumes

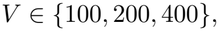

with 1000 independent realizations initialized in each of the two deterministic controller branches, yielding 2000 trajectories per volume. For branch *i* ∈ {1, 2}, the initial concentration vector is

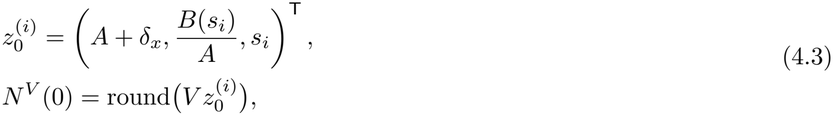

where *δ*_*x*_ = 0.1 and rounding is performed componentwise.

The controller is initialized at the molecular populations *n*_1_ = *V* and *n*_2_ = 3*V*, consistent with the initial conditions used in Section 3.4. The oscillator populations are initialized near the corresponding unstable planar equilibria *c*_*i*_, rather than on the periodic orbits Γ_*i*_. The initial transient dynamics are retained in all simulations.

Each realization is simulated over the common time interval [0, *T* ], with *T* = 5000. Relative to the deterministic periods reported in Table 2, this observation horizon corresponds to

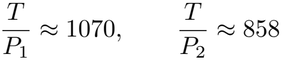

reference periods. Although the observation interval is long relative to the deterministic oscillation periods, it remains comparable to the mean controller first-passage times at *V* = 400 (Table 3). All trajectories are retained, including those without a transition within the observation interval.

The SSA is implemented in Python using Numba [27]. For trajectory *r* ∈ {0, …, 999} initialized in branch *i* at volume *V*, the Mersenne Twister pseudorandom number generator is initialized with the seed

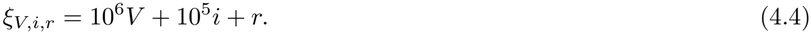

This initialization ensures reproducibility of individual trajectories independently of their assignment to computational threads within the specified implementation.

The ensembles contain approximately 1.78 × 10^10^, 3.61 × 10^10^, and 7.51 × 10^10^ reaction events at *V* = 100, 200, and 400, respectively. All confirmation criteria introduced in Section 4.2 are evaluated online on these same realizations, enabling paired comparisons between detector variants.

Two numerical consistency checks are performed. First, the online confirmation algorithm is compared with an independent offline implementation applied to fully recorded trajectories, yielding identical qualification times on the trajectories used for this comparison. Second, the empirical controller first-passage distributions are compared with the exact birth–death distributions established in Section 3.4. The agreement reported in Figure F.1 and Table F.1 supports the consistency of the simulated controller dynamics with the exact stochastic model.

### 4.2 Definition and confirmation of oscillatory states

The two attracting deterministic periodic orbits Γ_1_ and Γ_2_ provide reference oscillatory regimes for the stochastic system. At finite reaction volumes, however, fluctuations in the controller and oscillator populations prevent an instantaneous assignment of a stochastic trajectory to either deterministic periodic orbit. We therefore introduce a history-dependent state assignment based on sustained residence in a controller region and the corresponding rotational response of the oscillator.

#### Controller visits

Using the controller regions defined in (3.5), we introduce the instantaneous controller label

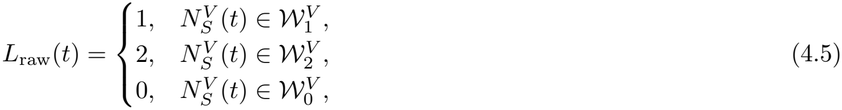

where the reference concentration thresholds are *s*_L_ = 1.4 and *s*_H_ = 2.6.

A visit to controller region *i* ∈ {1, 2} is a maximal time interval on which *L*_raw_(*t*) = *i*. We denote the entry and exit times of a visit by *t*_*e*_ and *t*_out_, respectively. If the initial controller population belongs to region *i*, the initial visit begins at *t*_*e*_ = 0. Leaving the region terminates the visit, and a subsequent entry initiates a new visit with both the residence clock and accumulated rotation reset.

#### Geometric rotation

During a visit to region *i*, the rotational motion of the oscillator is measured relative to the corresponding deterministic planar equilibrium

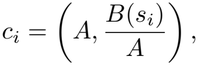

with

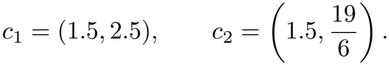

The geometric angle is defined by

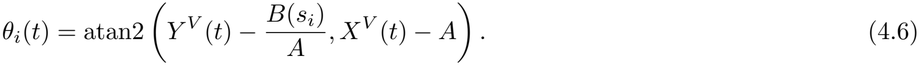

Let *t*_*k*_ denote the successive reaction times strictly within the visit, with the entry state providing the initial angle *θ*_*i*,0_. To account for the discontinuity of the principal angular coordinate, define the wrapped angular increment

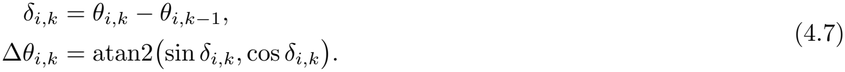

The accumulated clockwise rotation during the current visit is then

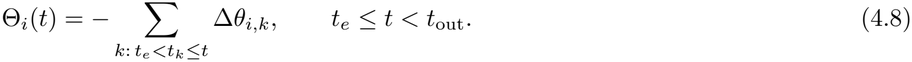

The negative sign accounts for the clockwise orientation of the deterministic periodic orbits about their corresponding planar equilibria. Motion in the opposite direction decreases Θ_*i*_.

The quantity Θ_*i*_ measures net geometric rotation rather than an isochronal phase. In particular, the angular condition does not require the stochastic trajectory to remain close to Γ_*i*_ in amplitude or in Euclidean distance.

#### Visit qualification

Let *α* ≥ 0 denote a residence multiplier and *κ* ≥ 0 a rotation threshold. A visit to controller region *i* qualifies at the earliest time *t* within the visit satisfying

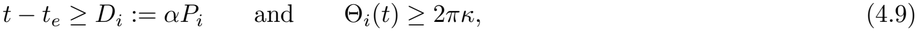

where *P*_*i*_ is the period of the deterministic reference orbit Γ_*i*_. When *κ* = 0, the angular condition is omitted, and when *α* = 0, no positive residence duration is required.

For the reference detector,

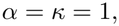

qualification therefore requires continuous residence in the target controller region for at least one reference period and a net clockwise rotation of at least one complete turn about *c*_*i*_.

Each visit can qualify at most once. Since Θ_*i*_ changes only at reaction times, whereas the residence clock evolves continuously, qualification can occur either at a reaction time or at the residence deadline *t*_*e*_ + *D*_*i*_ within a holding interval for which the angular condition is already satisfied. Both possibilities are evaluated directly by the online detector, without imposing an additional temporal sampling grid.

#### Confirmed-state process

Let *t*_0_ denote the time of the first qualified visit. This qualification establishes the initial operational state and is not counted as a transition. For *t* ≥ *t*_0_, define

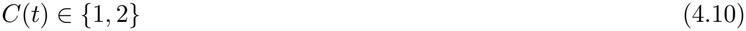

as the controller region associated with the most recent qualified visit. Before *t*_0_, the confirmed state remains unassigned.

The confirmed state persists through excursions into the intermediate region and through visits that do not satisfy the qualification criteria. A confirmed transition *i* → *j*, with *j* ≠ *i*, occurs when a visit to region *j* qualifies while the most recent confirmed state is *i*. Subsequent qualification of the current state does not constitute a transition.

The residence-only detector is obtained by retaining the same residence requirement and setting *κ* = 0. The raw controller alternations are obtained from the ordered sequence of visits to regions 1 and 2, with repeated visits to the same region not counted as transitions.

For each detector, the first label in its corresponding visit sequence establishes the baseline. The residence-qualified and confirmed visit sequences are nested subsequences of the raw visit sequence. Consequently, the pathwise transition-count inequalities in (3.21) remain valid even when the first qualified regions differ between detector variants.

The distinction between the instantaneous controller label and the history-dependent confirmed state is illustrated in Figure 4.

**Figure 4:**
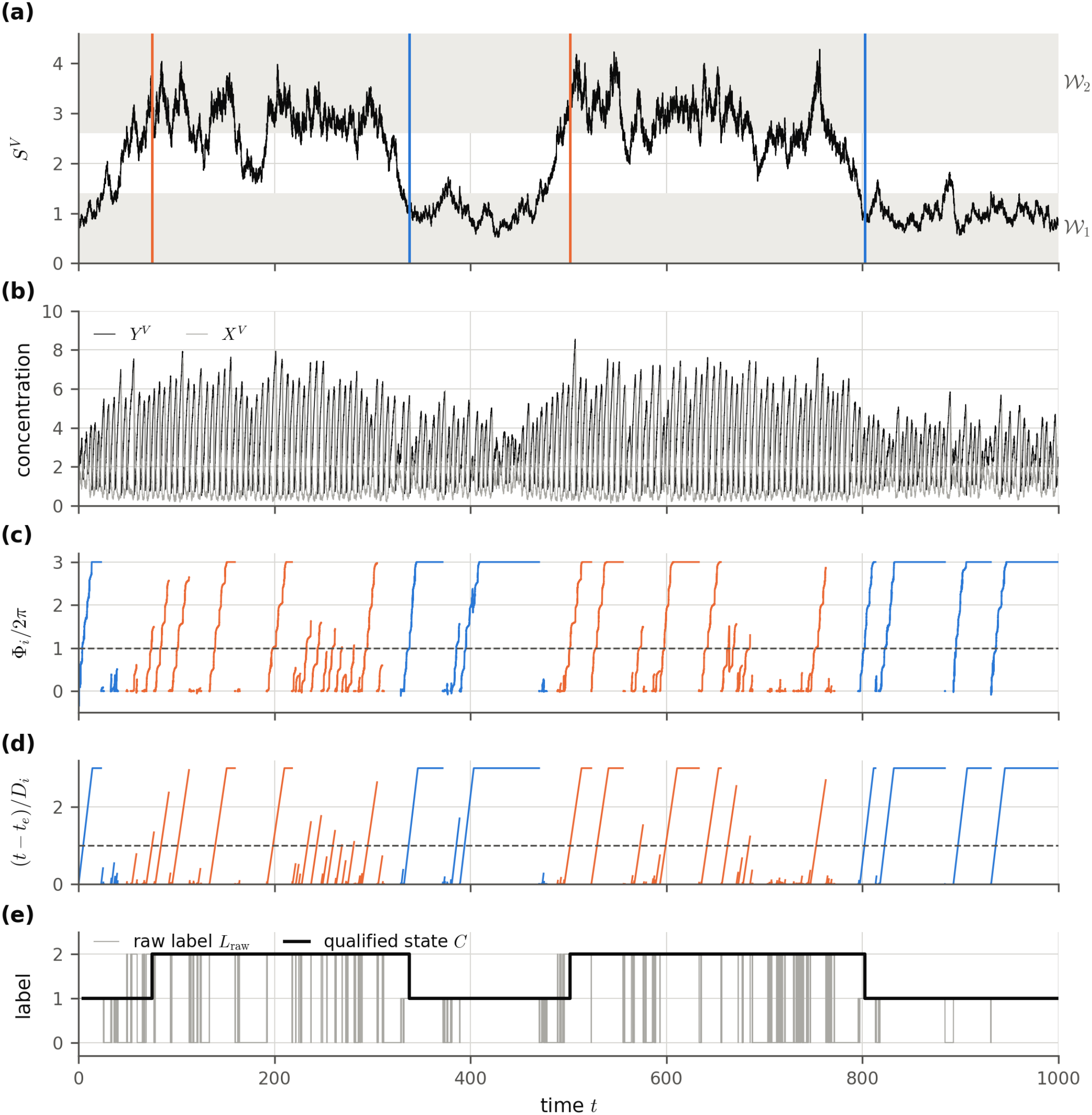
Illustration of the reference confirmation procedure for a full-network stochastic trajectory at *V* = 100, initialized in controller branch 1. (a) Controller concentration *S*^*V*^ (*t*). Shaded regions indicate the low and high controller regions, and vertical lines denote confirmed transitions into state 1 (blue) and state 2 (orange). (b) Oscillator concentrations *X*^*V*^ (*t*) and *Y* ^*V*^ (*t*). (c) Accumulated net clockwise rotation Θ_*i*_(*t*)*/*(2*π*) during the current controller visit, reset at each entry and displayed up to a value of 3. (d) Normalized residence clock (*t* − *t*_*e*_)*/D*_*i*_, also reset at each entry and displayed up to a value of 3. The horizontal dashed lines in (c) and (d) indicate the angular and residence thresholds of the reference qualification rule (4.9). (e) Instantaneous controller label *L*_raw_ (gray) and confirmed state *C* (black). The confirmed-state process retains its previous assignment through unsuccessful controller visits and changes state only when both qualification requirements are satisfied.

#### Angular singularity

The geometric angle in (4.6) is undefined when the oscillator concentrations coincide with *c*_*i*_. For the numerical implementation, we extend the angular coordinate by assigning atan2(0, 0) = 0. This assignment constitutes a numerical convention at the angular singularity rather than a geometrically defined phase.

Additional lattice-specific details, reaction-event observations, and limitations of this convention are given in Appendix G.

#### Detector variants

To distinguish the effects of the residence and rotation requirements and assess sensitivity to the controller region boundaries, we consider the detector variants listed in Table 4. All variants are evaluated on the same stochastic trajectories. The resulting comparisons are therefore paired, avoiding additional variability associated with independently generated ensembles.

**Table 4.** Confirmation criteria used to characterize oscillatory switching. The parameters *α* and *κ* determine the minimum residence duration *αP*_*i*_ and the required net clockwise rotation 2*πκ*, respectively. All variants are evaluated on the same stochastic trajectories, allowing paired comparisons of the effects of the qualification requirements and controller region boundaries.

| Detector variant | Controller regions | *α* | *κ* |
|---|---|---|---|
| Reference | *s* ≤ 1.4, *s* ≥ 2.6 | 1 | 1 |
| Residence only | *s* ≤ 1.4, *s* ≥ 2.6 | 1 | 0 |
| Rotation only | *s* ≤ 1.4, *s* ≥ 2.6 | 0 | 1 |
| Half-period residence | *s* ≤ 1.4, *s* ≥ 2.6 | 0.5 | 1 |
| Two-period residence | *s* ≤ 1.4, *s* ≥ 2.6 | 2 | 1 |
| Two turns | *s* ≤ 1.4, *s* ≥ 2.6 | 1 | 2 |
| Wider separation | *s* ≤ 1.3, *s* ≥ 2.7 | 1 | 1 |
| Narrower separation | *s* ≤ 1.5, *s* ≥ 2.5 | 1 | 1 |

#### Minimum confirmed-state residence

The residence requirement introduces a deterministic lower bound on the time between successive confirmed transitions. This property imposes a structural restriction on Markov representations of the confirmed-state process.

##### Proposition 5

(**Minimum operational residence)**

*Suppose a confirmed transition into state i occurs at time t*_*i*_, *and let*

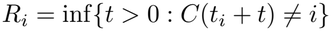

*denote the subsequent operational residence time, with R*_*i*_ = ∞ *if no subsequent transition occurs. Then*

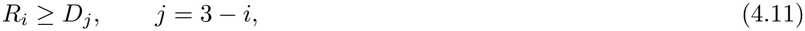

*almost surely. Consequently, if D*_*j*_ *>* 0, *the residence time in state i cannot have an exponential distribution with a positive rate parameter. In particular, the confirmed-state process cannot be represented exactly by a homogeneous two-state continuous-time Markov chain with positive exit rates*.

*Proof*. At the confirmation time *t*_*i*_, the controller belongs to 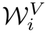. Since 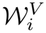 and 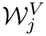 are disjoint, the next confirmed transition requires a subsequent visit to 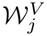 beginning at some time *u* ≥ *t*_*i*_. By (4.9), this visit cannot qualify before *u* + *D*_*j*_. Therefore,

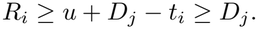

In a homogeneous two-state continuous-time Markov chain with positive exit rate *q*_*ij*_, the residence time in state *i* is exponentially distributed and satisfies

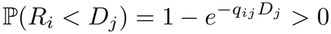

whenever *D*_*j*_ *>* 0. This contradicts (4.11).

Proposition 5 concerns an exact Markov representation on all time scales. It does not exclude the use of an approximate two-state rate description on time scales much longer than the qualification durations. We therefore distinguish descriptive transition frequencies from transition rates associated with an exact Markov model.

### 4.3 Statistical observables and inference

The operational state definition permits several complementary characterizations of stochastic switching, including first-passage statistics, qualification delays, transition frequencies, and operational residence-time distributions. These quantities distinguish the controller-level transition dynamics from the additional effects of oscillatory confirmation.

#### First-passage times and qualification delays

For a trajectory initialized in controller branch *i*, let *j* = 3 − *i* denote the opposite branch. We define *τ*_*j*_ as the first raw entry time into 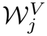, consistent with Section 3.2. Similarly, let 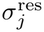 and *σ*_*j*_ denote the first qualification times of region *j* under the residence-only and reference detectors, respectively. These first-qualification times are defined independently of whether the corresponding qualification establishes a detector baseline or constitutes a confirmed transition.

For the reference residence multiplier, the pathwise ordering

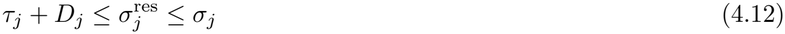

holds. Indeed, a visit cannot satisfy the residence requirement before *D*_*j*_ time units have elapsed since its entry, and every visit satisfying both confirmation requirements must also satisfy the residence requirement.

For trajectories with finite qualification times, define the residence and rotation contributions to the qualification delay by

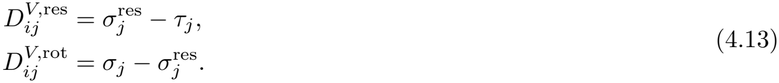

The total qualification delay defined in (3.25) therefore satisfies

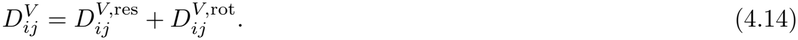

The residence contribution includes the required continuous residence duration and any additional time associated with unsuccessful visits. Similarly, the rotation contribution measures the additional delay introduced by imposing the angular condition and may include subsequent controller excursions. Neither contribution necessarily represents the intrinsic response time of the oscillator alone.

For first-passage quantities observed over the finite simulation horizon *T*, trajectories without the corresponding event are treated as right-censored at *T* . The hit probability is the probability that the event occurs within the observation interval. The restricted mean first-passage time is

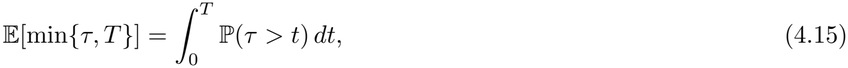

where *τ* denotes the first-passage or first-qualification time under consideration.

For comparisons of qualification delays, the conditioning on observed qualification events is stated explicitly when reporting the corresponding statistics.

#### Transition counts and exit frequencies

Let 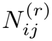 denote the number of confirmed transitions from state *i* to state *j* along trajectory *r*. The corresponding ensemble transition count is

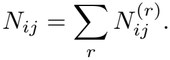

The total exposure of operational state *i* is defined by

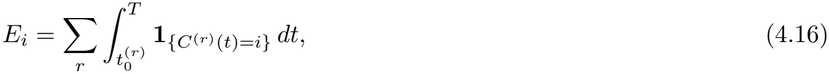

where 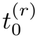 denotes the baseline qualification time of trajectory *r*. Trajectories without a qualified visit contribute zero confirmed-state exposure.

For *E*_*i*_ *>* 0, the descriptive exit frequency is defined as

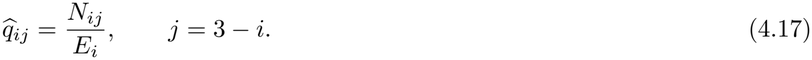

Under a homogeneous two-state continuous-time Markov model, this expression would correspond to the maximum-likelihood estimator of the transition rate *q*_*ij*_.

However, Proposition 5 excludes such a model as an exact description of the confirmed-state process when the residence thresholds are positive. We therefore interpret 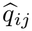 as an empirical exit frequency per unit confirmed-state exposure.

For comparison, we define the reciprocal controller mean first-passage times

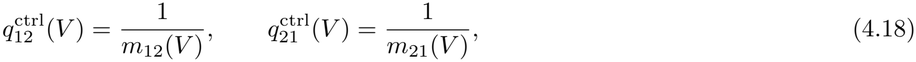

where

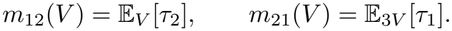

These quantities provide reference inverse time scales for controller passage from the prescribed initial populations. They are not assumed to be exact transition intensities of a two-state Markov process.

#### Operational residence-time distributions

An operational residence interval begins at a confirmed transition into a state and terminates at the next confirmed transition into the opposite state. The interval beginning at the baseline qualification is excluded from the residence-time analysis, since its initialization differs from that of intervals beginning at confirmed transitions.

An interval that remains incomplete at *T* is treated as right-censored. The operational residence-time survival functions are estimated using the Kaplan–Meier method [28].

To characterize age dependence in the exit statistics, we partition the residence-time axis at the mean completed residence duration *a*. Let *d*_*<a*_ and *d*_≥*a*_ denote the numbers of observed exits before and at or after *a*, respectively, and let *Y*_*<a*_ and *Y*_≥*a*_ denote the corresponding accumulated exposure times. We define the empirical age-stratified exit-frequency ratio

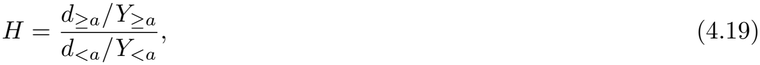

whenever the denominator is positive and the required exposures are nonzero.

For an exponential residence-time distribution, the underlying hazard is constant, so the corresponding population exit-frequency ratio equals one. Values of *H* greater than one indicate a larger empirical exit frequency in the later age interval than in the earlier interval. This statistic provides a descriptive measure of age dependence rather than a complete characterization of the residence-time hazard.

#### Statistical uncertainty

Individual stochastic trajectories constitute the independent sampling units. Multiple transitions and residence intervals within a trajectory are generally dependent and are therefore not treated as independent observations.

Confidence intervals for ensemble counts, transition frequencies, filtering fractions, and age-stratified exit-frequency ratios are constructed using percentile bootstrap intervals [29]. For each reaction volume, 2000 bootstrap samples are generated by resampling complete trajectories with replacement within each initial controller branch. The statistics are recomputed for each bootstrap sample, and the 2.5th and 97.5th percentiles determine the reported 95% confidence intervals.

For comparisons between detector variants, all detector outputs associated with a given trajectory are resampled jointly, preserving the paired structure of the data.

Individual first-passage probabilities by time *T* are estimated from the corresponding fractions of trajectories exhibiting the event within the observation interval. Two-sided 95% confidence intervals are computed using the Clopper–Pearson method [30].

Agreement between the empirical raw controller first-passage distributions and the theoretical distributions in (3.19) is quantified using the Kolmogorov distance restricted to the observation interval,

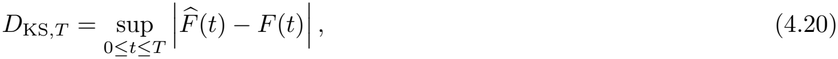

where 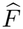 and *F* denote the empirical and theoretical cumulative first-passage distributions, respectively.

Since all trajectories are observed over the common interval [0, *T* ], the empirical cumulative distribution is evaluated on this interval without extrapolating beyond the observation horizon. The conventional full-distribution Kolmogorov reference probabilities provide conservative *p*-values for the restricted statistic under the specified theoretical first-passage law.

## 5 Results

The exact controller analysis in Section 3 characterizes stochastic passages between the two controller regions independently of the oscillator dynamics. We now investigate how these passages translate into confirmed transitions between the oscillatory regimes of the full reaction network. Particular attention is given to the dependence of switching statistics on the reaction volume, the respective contributions of the residence and rotation requirements, and the extent to which the confirmed-state dynamics admit an approximate two-state rate description.

### 5.1 Volume dependence of confirmed switching

Table 5 summarizes the transition statistics obtained from the 2000 stochastic trajectories at each reaction volume. Under the reference confirmation criteria, the mean numbers of confirmed transitions per trajectory are 15.2, 6.0, and 1.06 at *V* = 100, 200, and 400, respectively. The decrease in transition frequency with increasing volume is consistent with the increasing controller first-passage times established in Section 3.4.

**Table 5.** Pooled transition counts over 2000 paths per volume (1000 per starting branch, *T* = 5000), all detectors evaluated on the same paths. Raw: alternations between 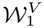 and 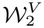; residence: residence requirement only; confirmed: residence and rotation. *E*_*i*_: exposure of the confirmed state *i*, in units of 10^6^; 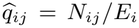, in units of 10^*−*3^, with 95% path-bootstrap intervals stratified by starting branch.

| *V* | Raw | Residence | Confirmed | *N*<sub>12</sub> | *N*<sub>21</sub> | *E*<sub>1</sub> | *E*<sub>2</sub> | 10<sup>3</sup> $\widehat{q}_{12}$ | 10<sup>3</sup> $\widehat{q}_{21}$ |
|---|---|---|---|---|---|---|---|---|---|
| 100 | 44030 | 30615 | 30316 | 15020 | 15296 | 6.84 | 3.13 | 2.195 [2.162, 2.227] | 4.881 [4.816, 4.947] |
| 200 | 14533 | 12119 | 12091 | 5905 | 6186 | 6.34 | 3.65 | 0.932 [0.909, 0.954] | 1.697 [1.659, 1.736] |
| 400 | 2242 | 2124 | 2123 | 999 | 1124 | 5.34 | 4.65 | 0.187 [0.176, 0.199] | 0.242 [0.229, 0.256] |

At all three simulated volumes, the descriptive exit frequency from state 2 exceeds that from state 1. This ordering agrees with that of the reciprocal controller mean first-passage times at these volumes (Table 3), despite the larger quasi-potential barrier associated with the transition from the high controller state to the low controller state.

To quantify the relationship between controller passage and confirmed switching, we compare the descriptive exit frequencies 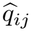 defined in (4.17) with the reciprocal controller mean first-passage times 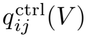 defined in (4.18). The resulting dimensionless ratios are

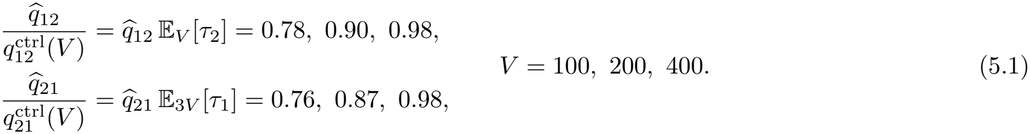

The corresponding 95% bootstrap confidence intervals are

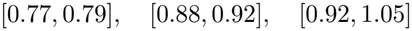

for transitions from state 1 to state 2, and

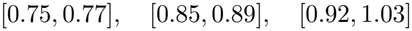

for transitions in the opposite direction.

At *V* = 100 and 200, the confirmed exit frequencies are smaller than the corresponding reciprocal controller mean first-passage times. The discrepancy decreases with increasing volume, and at *V* = 400 the confidence intervals contain unity.

These comparisons involve distinct statistical observables: the controller first-passage times are conditioned on initialization at the deterministic controller equilibria, whereas the confirmed exit frequencies are computed from the operational state occupancies following qualification. Nevertheless, the numerical results indicate that the controller passage time scale becomes an increasingly accurate reference for the observed confirmed switching frequencies over the range of volumes considered.

### 5.2 First-passage and qualification statistics

The exit frequencies characterize repeated transitions over the observation interval. To examine the effect of the confirmation requirements on individual passages, we additionally compare the first raw controller entry *τ*_*j*_ with the first qualification time *σ*_*j*_ of the opposite region, as defined in Section 4.3.

Table 6 reports the numbers of trajectories entering and qualifying the opposite controller region within the observation horizon *T* = 5000, separately for each initial controller branch.

**Table 6.**
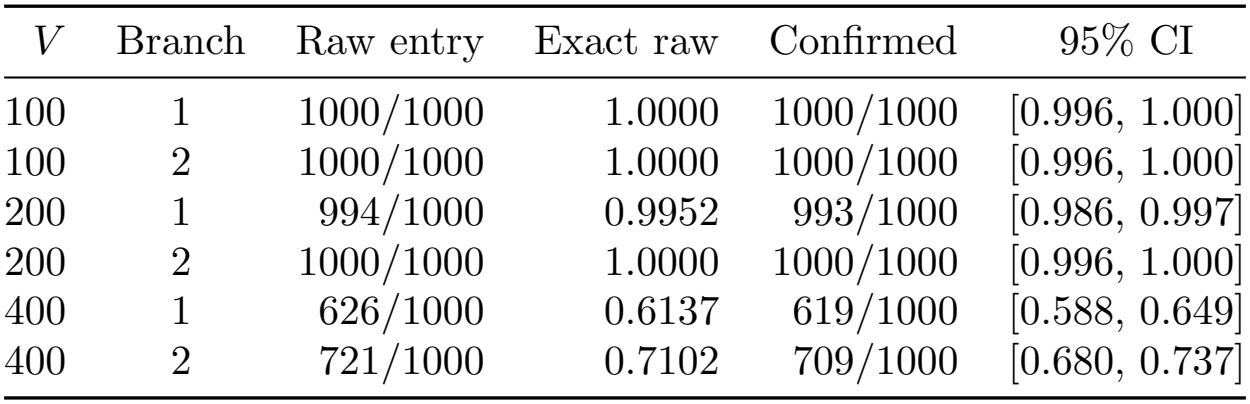
First entry into, and first confirmed qualification of, the state opposite to the starting branch by *T* = 5000. The exact column is the controller probability Pr(*τ* ≤ *T* ) of raw entry. Intervals for confirmed hits are individual two-sided 95% Clopper–Pearson intervals.

At *V* = 100, all trajectories qualify the opposite region within the observation interval. At *V* = 200, qualification is observed for all trajectories except seven initialized in branch 1. The effect of the finite observation horizon becomes more pronounced at *V* = 400.

For trajectories initialized in branch 1 at *V* = 400, 626 of the 1000 realizations enter the opposite controller region, and 619 subsequently satisfy both confirmation requirements. For trajectories initialized in branch 2, the corresponding numbers are 721 and 709. The observed raw-entry probabilities are consistent with the exact controller first-passage probabilities of 0.614 and 0.710, respectively, obtained from (3.19).

Thus, the difference between the numbers of raw entries and qualifications is small relative to the number of trajectories that do not enter the opposite controller region within the observation interval. At this volume, the finite observation horizon is the principal limitation on the number of observed first qualifications.

The distinction between raw entry and qualification remains important even when their probabilities of occurrence by *T* are similar, since a successful qualification can occur substantially later than the initial controller entry. These delays are examined below.

### 5.3 Contributions of residence and rotation to state confirmation

The reference detector combines two requirements: continuous residence in the target controller region and net rotational motion of the oscillator about the corresponding planar equilibrium. To distinguish their contributions, we compare the raw controller alternations, residence-only transitions, and confirmed transitions obtained from the same stochastic trajectories.

Figure 5(a)–(b) shows the transition counts and the corresponding reductions introduced by each confirmation requirement. Consistent with the pathwise inequalities in (3.21), the residence and rotation requirements successively reduce the number of detected transitions.

**Figure 5:**
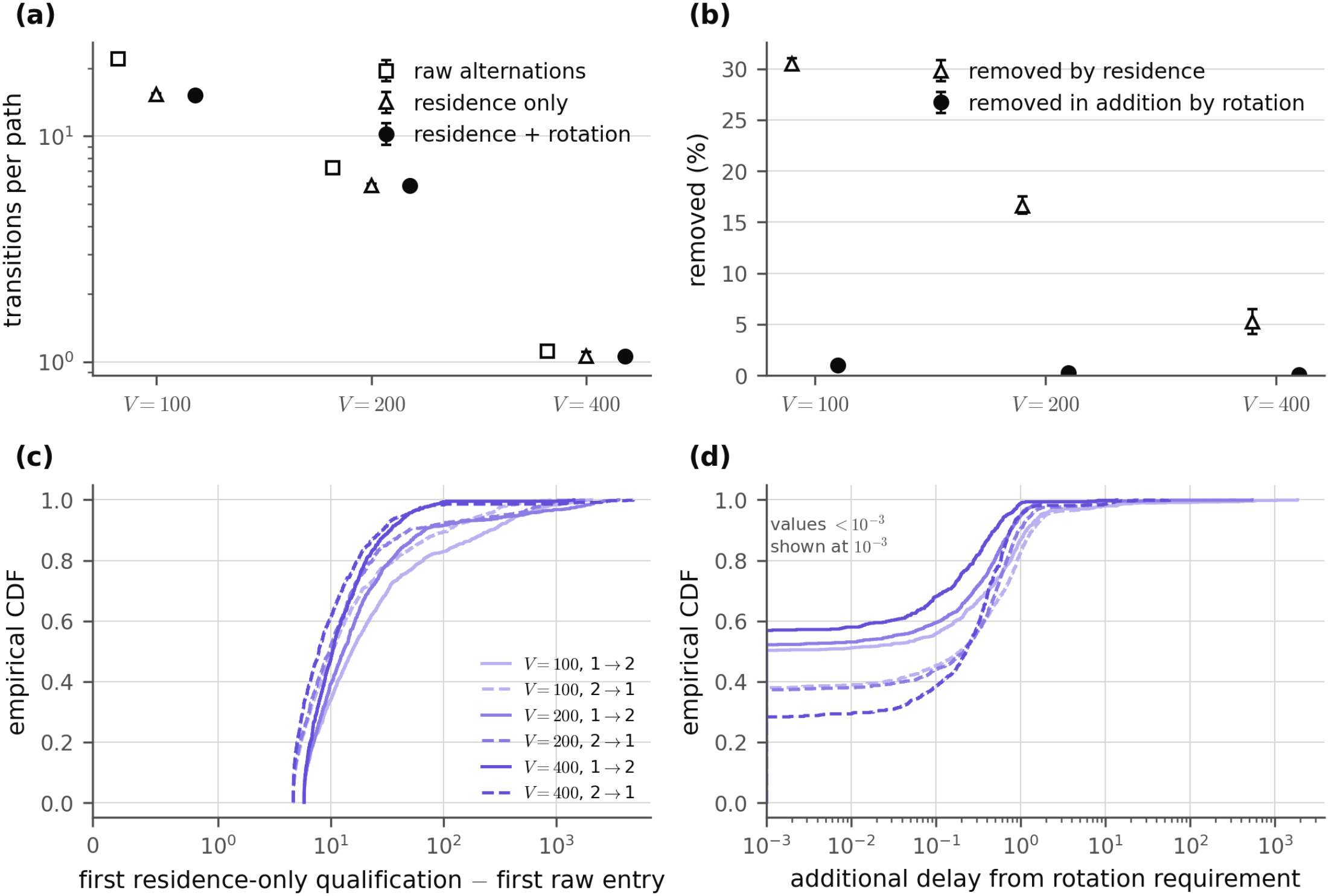
Contributions of the residence and rotation requirements to confirmed oscillatory switching. All detector variants are evaluated on the same stochastic trajectories. (a) Mean numbers of raw controller alternations, residence-only transitions, and confirmed transitions per trajectory. (b) Percentage of raw alternations removed by the residence requirement and percentage of residence-only transitions additionally removed by the rotation requirement. The residence requirement accounts for most of the transition filtering, with both filtering fractions decreasing as the reaction volume increases. (c) Residence qualification delay 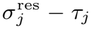. (d) Additional rotation qualification delay 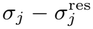. Delay statistics are evaluated for trajectories qualifying the opposite region by *T* = 5000, with solid and dashed curves corresponding to transitions 1 → 2 and 2 → 1, respectively. Error bars indicate 95% path-level bootstrap confidence intervals.

The residence requirement removes 30.5%, 16.6%, and 5.3% of the raw controller alternations at *V* = 100, 200, and 400, respectively. The additional rotation requirement removes 0.98%, 0.23%, and 0.05% of the residence-only transitions at the corresponding volumes.

Thus, for the reference parameters *α* = *κ* = 1, continuous residence accounts for most of the reduction in transition counts. The decreasing filtering fractions with increasing volume are consistent with the reduction in the magnitude of intrinsic fluctuations and, consequently, a reduced tendency for brief excursions across the controller region boundaries.

To characterize the temporal effects of the confirmation requirements, we examine the decomposition

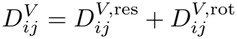

introduced in (4.13) and (4.14). The corresponding delay statistics are reported in Table 7 and Figure 5(c)–(d). These comparisons are restricted to trajectories that qualify the opposite controller region under the reference detector by *T* .

**Table 7.** Delays to the first qualification of the opposite state, for paths in which it occurs by *T* . Residence delay: first residence-only qualification minus first raw entry. Rotation delay: first confirmed qualification minus first residence-only qualification; the last column is the percentage of paths in which it is zero.

|  |  |  | Residence delay |  | Rotation delay |  |  |
| *V* | Direction | Paths | Median | Mean | Median | Mean | Zero (%) |
|---|---|---|---|---|---|---|---|
| 100 | 1 → 2 | 1000 | 15.4 | 91.7 | 0.00 | 5.89 | 50 |
| 100 | 2 → 1 | 1000 | 10.4 | 42.6 | 0.19 | 1.96 | 38 |
| 200 | 1 → 2 | 993 | 13.0 | 101.3 | 0.00 | 0.92 | 52 |
| 200 | 2 → 1 | 1000 | 9.8 | 55.1 | 0.21 | 0.57 | 37 |
| 400 | 1 → 2 | 619 | 10.4 | 21.9 | 0.00 | 0.19 | 57 |
| 400 | 2 → 1 | 709 | 7.9 | 48.2 | 0.23 | 0.58 | 28 |

By construction, the residence delay satisfies

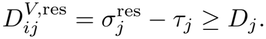

Across the simulated volumes and transition directions, the median residence delays range from approximately 8 to 15 time units, whereas their means range from 22 to 101 time units.

The differences between the means and medians reflect the presence of occasional long qualification delays. These delays arise when the initial visits to the target controller region terminate before the residence requirement is satisfied, so that qualification is deferred until a subsequent visit.

At *V* = 100, the mean residence delays are approximately 92 and 43 time units for upward and downward passage, respectively. For comparison, the corresponding unconditional controller mean first-passage times are 355.10 and 156.18. The additional time associated with residence qualification is therefore appreciable relative to the underlying controller passage time scale at this volume.

The rotation delay

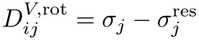

vanishes in 50–57% of the trajectories qualifying in the direction 1 → 2 and in 28–38% of those qualifying in the direction 2 → 1. In these trajectories, the oscillator has already satisfied the angular condition when the residence requirement is first met.

Across the simulated volumes and transition directions, the median additional rotation delay is at most 0.23 time units, which is small relative to either deterministic reference period. The largest mean rotation delay is approximately 5.9 time units, observed for transitions 1 → 2 at *V* = 100. This larger mean results from a small number of trajectories for which the first residence-qualified visit fails to satisfy the angular requirement, delaying confirmation until a subsequent visit.

The directional asymmetry in the rotation delays may be related to the different periods of the two deterministic reference orbits, with *P*_1_ *< P*_2_. During a transition, residual oscillatory dynamics associated with the initial branch may influence the rate of angular accumulation relative to the residence threshold of the target branch. The present analysis, however, does not directly measure the transient angular frequency during these passages.

Overall, the numerical results indicate that the residence requirement is the principal source of both transition filtering and qualification delays for the reference detector. The comparatively small additional effect of the rotation requirement is specific to the parameter regime and qualification thresholds considered here.

### 5.4 Operational residence times and departures from exponentiality

The confirmed-state process depends on the history of controller visits and the rotational response of the oscillator. In particular, Proposition 5 excludes an exact homogeneous two-state continuous-time Markov representation when the residence thresholds are positive. We now examine how this structural restriction is reflected in the observed residence-time distributions.

Figure 6 presents the Kaplan–Meier estimates of operational residence-time survival following confirmed transitions.

**Figure 6:**
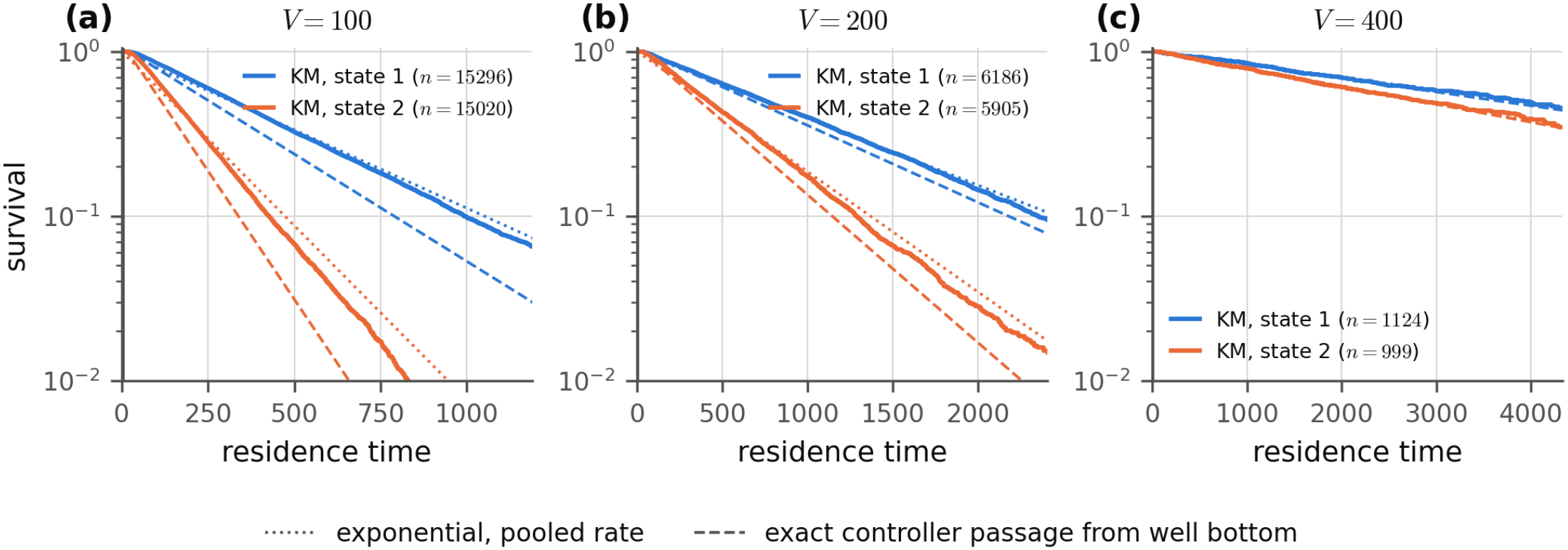
Survival distributions of operational residence times following confirmed transitions under the reference detector. Solid curves denote Kaplan–Meier survival estimates for states 1 and 2, with the corresponding numbers of observed residence intervals indicated. Dotted curves represent exponential survival functions parameterized by the descriptive exit frequencies computed from the same intervals. Dashed curves denote the exact controller first-passage survival probabilities obtained from (3.19), initialized at *n* = *V* for passage from state 1 and *n* = 3*V* for passage from state 2. The thin vertical line indicates *P*_1_, the smaller of the minimum operational residence durations established in Proposition 5. Differences between the operational and controller survival distributions are more apparent at smaller reaction volumes, whereas the distributions become increasingly difficult to distinguish within the available observation horizon at *V* = 400.

For states 1 and 2, respectively, the shortest completed operational residence times are 11.3 and 12.4 at *V* = 100, 20.1 and 17.2 at *V* = 200, and 41.0 and 37.1 at *V* = 400. All these durations exceed the deterministic lower bounds

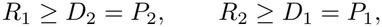

established in Proposition 5.

Although the residence-time survival curves are approximately linear on a semilogarithmic scale over substantial portions of the observed time range, deviations from an exponential residence-time distribution are apparent at the smaller reaction volumes.

To quantify differences in the exit statistics between shorter and longer residence ages, we evaluate the age-stratified exit-frequency ratio *H* defined in (4.19). The results are summarized in Table 8.

**Table 8.** Operational residence intervals after confirmed transitions (reference detector). *a*: mean completed residence. Hazard ratio: exits per unit exposure after *a* divided by exits per unit exposure before *a* (Kaplan–Meier-compatible, censoring at *T* included); it equals one for an exponential law. 95% path-bootstrap intervals. Last column: the same ratio, with the same *a*, for the exact controller passage from the well bottom (*n* = *V* for state 1, *n* = 3*V* for state 2), computed from (3.19).

| *V* | State | Intervals | Exits | *a* | Hazard ratio [95% CI] | Controller |
|---|---|---|---|---|---|---|
| 100 | 1 | 15296 | 13932 | 414 | 1.13 [1.09, 1.17] | 1.10 |
| 100 | 2 | 15020 | 14384 | 197 | 1.31 [1.27, 1.35] | 1.17 |
| 200 | 1 | 6186 | 4890 | 825 | 1.10 [1.04, 1.17] | 1.08 |
| 200 | 2 | 5905 | 5208 | 519 | 1.14 [1.08, 1.21] | 1.10 |
| 400 | 1 | 1124 | 380 | 1414 | 0.98 [0.80, 1.19] | 1.05 |
| 400 | 2 | 999 | 416 | 1349 | 1.00 [0.82, 1.22] | 1.05 |

At *V* = 100, the estimated ratios are *H* = 1.13 and 1.31 for states 1 and 2, respectively. At *V* = 200, the corresponding values are 1.10 and 1.14. The bootstrap confidence intervals exclude unity in all four cases, indicating larger average exit frequencies in the later residence-age intervals.

For comparison, the corresponding ratios computed from the exact controller first-passage distributions, using the same age divisions, are 1.10 and 1.17 at *V* = 100, and 1.08 and 1.10 at *V* = 200. Thus, departures from exponential passage statistics are already present in the autonomous controller. The larger ratios observed for the confirmed states indicate additional differences between the controller first-passage statistics and the operational residence statistics.

At *V* = 400, the estimated age-stratified ratios are

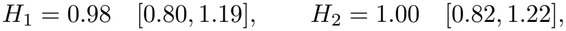

where brackets denote 95% bootstrap confidence intervals. Both intervals contain unity. However, only 380 and 416 operational residence intervals are completed for states 1 and 2, respectively, with the remaining intervals right-censored at the observation horizon.

The resulting statistical uncertainty limits the ability to resolve departures from exponential residence-time behavior at this volume. In particular, consistency of the estimated ratios with unity does not establish an exponential residence-time distribution or an exact Markov description.

At *V* = 100 and 200, the operational residence-time survival curves generally exceed the exact controller first-passage survival curves initialized at the deterministic controller equilibria. This difference becomes less apparent at *V* = 400.

The comparison reflects both the qualification requirements and the different initialization of the two observables: controller first passage begins at *n* = *V* or *n* = 3*V*, whereas operational residence begins at a confirmed transition. Consequently, the difference between their survival distributions cannot be attributed exclusively to the qualification delay.

Together, these results support the use of descriptive exit frequencies as approximate characterizations of switching on sufficiently long time scales, while retaining the distinction between such an approximation and the exact history-dependent dynamics of the confirmed-state process.

### 5.5 Sensitivity to the confirmation criteria

The preceding results are based on the reference confirmation parameters *α* = *κ* = 1 and the controller region boundaries *s*_L_ = 1.4 and *s*_H_ = 2.6. To assess the dependence of the observed switching statistics on these choices, we compare the detector variants defined in Table 4.

All variants are applied to the same stochastic trajectories, so the comparisons isolate the effects of the confirmation criteria without introducing between-ensemble variability.

Figure 7 compares the descriptive exit frequencies 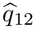 and 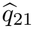 across the detector variants and reaction volumes.

**Figure 7:**
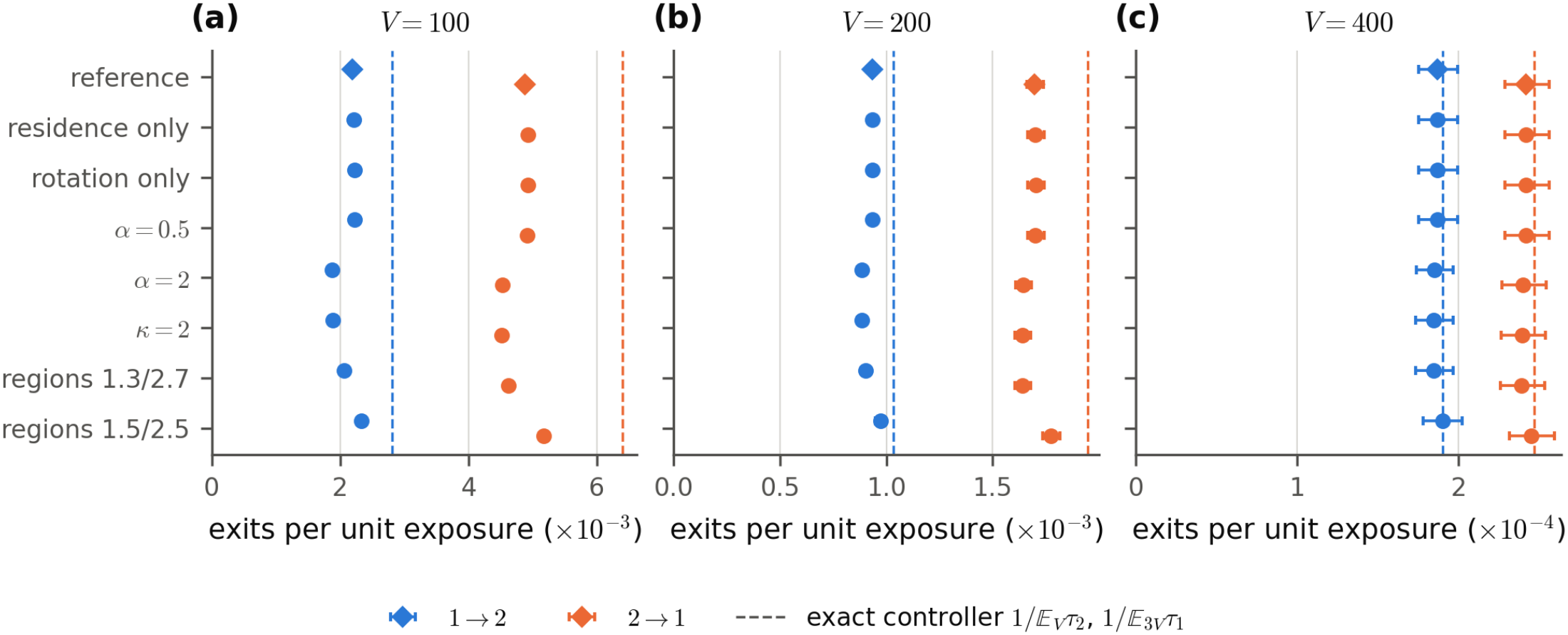
Sensitivity of the descriptive exit frequencies to the operational confirmation criteria. The frequencies 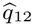 and 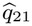 defined in (4.17) are shown for the detector variants specified in Table 4, evaluated on the same stochastic trajectories. Diamonds indicate the reference detector, and error bars denote 95% path-level bootstrap confidence intervals. Vertical dashed lines indicate the reciprocal controller mean first-passage times 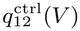 and 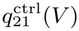. At smaller volumes, increasing the residence or rotation thresholds and increasing the separation between controller regions reduce the observed exit frequencies. The variation across detector definitions decreases with increasing reaction volume.

At *V* = 100, the residence-only, rotation-only, and half-period residence variants change the descriptive exit frequencies by at most 1.3% relative to the reference detector. Thus, the aggregate switching frequencies are relatively insensitive to the removal of either individual requirement or to a moderate reduction in the residence duration.

Increasing the qualification requirements has a more pronounced effect. Requiring two reference periods of residence (*α* = 2) or two net clockwise rotations (*κ* = 2) reduces the exit frequencies by approximately 7–14% at *V* = 100. The frequencies obtained from these two variants are similar, consistent with their longer qualification time scales.

The location of the controller region boundaries also influences the observed switching frequencies. Increasing the separation between the regions to *s*_L_ = 1.3 and *s*_H_ = 2.7 decreases the exit frequencies by approximately 6% at *V* = 100. Conversely, reducing the separation to *s*_L_ = 1.5 and *s*_H_ = 2.5 increases the frequencies by approximately 6%.

These changes are consistent with the dependence of controller passage and qualification on the distance between the target regions and the deterministic controller equilibria.

The maximum relative change in the descriptive exit frequencies across all detector variants decreases from approximately 14% at *V* = 100 to 5% at *V* = 200 and 1.6% at *V* = 400.

Moreover, at all three volumes, the exit frequencies obtained from the residence-only and rotation-only detectors agree to within 0.4%. This agreement indicates that, for the present model and parameter regime, the two requirements yield similar aggregate switching frequencies. It does not imply that they qualify the same visits or produce identical qualification times on individual trajectories.

The decreasing sensitivity to the confirmation criteria, together with the agreement between confirmed exit frequencies and reciprocal controller mean first-passage times at *V* = 400, indicates that the controller passage time scale increasingly dominates the observed switching statistics over the investigated volume range. These numerical observations are consistent with, but do not establish, equality of the leading exponential time scales of controller passage and confirmed oscillatory switching as *V* → ∞.

## 6 Discussion and Conclusions

In this work, we investigated stochastic transitions between coexisting oscillatory regimes in a mass-action reaction network consisting of a bistable Schlögl-type controller unidirectionally coupled to a Brusselator oscillator. The deterministic system admits two orbitally asymptotically stable periodic orbits separated by an invariant basin boundary containing a saddle periodic orbit. The autonomy of the controller distinguishes this construction from fully coupled multistable oscillatory systems, allowing the stochastic mechanism responsible for transitions between controller regions to be analyzed independently of the oscillator response.

The exact birth–death representation of the controller reveals a distinction between deterministic stability and stochastic state preference. Although both deterministic controller equilibria are asymptotically stable, their relative stochastic persistence depends on the reaction volume. At moderate volumes, the low controller region has greater stationary probability and a longer mean first-passage time to the opposite region. The large-volume analysis, however, establishes that the high controller state is asymptotically preferred because of its deeper quasi-potential minimum and larger transition barrier. The reversal occurs at distinct volumes for the mean first-passage times and stationary region probabilities. Thus, although these observables share the same leading exponential asymmetry, their finite-volume behavior differs. This result illustrates the importance of retaining finite-volume stochastic effects when characterizing multistable chemical reaction networks.

The exact controller statistics provide a reference for distinguishing noise-induced controller passages from confirmed changes of oscillatory regime. For the reference confirmation criteria, continuous residence in the target controller region accounts for most of the reduction in transition counts, whereas the additional rotation requirement has a comparatively small effect. Both contributions decrease over the investigated range of reaction volumes. The similarity between the exit frequencies obtained from the residence-only and rotation-only detectors suggests that, for the present parameter regime, the two requirements identify comparable aggregate switching time scales. This agreement does not imply equivalence of the two criteria at the level of individual trajectories. In particular, the deterministic oscillator remains in an oscillatory parameter regime for every positive controller concentration, and the two attracting periodic orbits are distinguished primarily by their concentration excursions and periods rather than by the presence or absence of oscillation.

The relative importance of the confirmation requirements also depends on the separation between the controller and oscillator time scales. The deterministic analysis shows that local relaxation of the controller occurs on longer time scales than the corresponding reference oscillation periods. As the reaction volume increases, the controller first-passage times grow exponentially, whereas the minimum residence durations required for confirmation remain independent of volume. Consistent with this separation of time scales, the descriptive exit frequencies of the confirmed-state process become increasingly close to the reciprocal controller mean first-passage times over the simulated volume range. Nevertheless, unsuccessful qualification attempts may introduce additional delays whose volume dependence is not determined by the minimum residence duration alone.

The lower bound in (3.24) establishes that the quasi-potential barriers of the autonomous controller also bound the exponential time scales of confirmed switching from below. The numerical results motivate the conjecture that confirmed switching inherits the same leading exponential rates as controller passage, namely

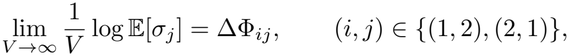

for the initialization and confirmation criteria considered here. Establishing the corresponding upper bound requires control of the oscillator dynamics following entry into the target region, the probability of successful qualification, and the time scales associated with repeated unsuccessful attempts. The deterministic limit on finite time intervals does not, by itself, establish these properties on exponentially long switching time scales. The equality of the exponential rates therefore remains an open mathematical question.

A further consequence of the confirmation procedure is the emergence of history-dependent operational states, despite the Markov property of the underlying molecular population process. The positive minimum residence time established in Proposition 5 rules out an exact homogeneous two-state continuous-time Markov representation with positive exit rates. The numerical residence-time distributions exhibit additional departures from a constant-hazard description at the smaller reaction volumes. Similar deviations are already present in the exact controller first-passage distributions, indicating that nonexponential passage statistics are not solely a consequence of the confirmation procedure. At larger volumes, the observed residence-time distributions are increasingly consistent with a constant-rate approximation, although the available data do not establish asymptotic exponentiality. Reduced descriptions incorporating residence-age dependence, such as semi-Markov models, provide a natural direction for further investigation.

Several limitations should be considered when interpreting these results. First, the full-network simulations are restricted to *V* = 100, 200, and 400. At the largest simulated volume, the controller mean first-passage times are comparable to the observation horizon, resulting in substantial right censoring and increased uncertainty in the residence-time statistics. Consequently, the reversal of stochastic state preference is established for the autonomous controller but has not been demonstrated directly for confirmed oscillatory switching. Second, the confirmation procedure uses a geometric angular coordinate, whose numerical extension at the corresponding planar equilibrium introduces a convention that may affect individual qualification events. Although the sensitivity analysis demonstrates robustness with respect to several residence thresholds, rotation thresholds, and controller region boundaries, sensitivity to the angular singularity has not been evaluated. Moreover, the confirmation criteria establish sustained controller residence accompanied by net rotational motion, rather than proximity to the deterministic reference orbit in amplitude, period, or phase.

The analytical tractability of the present network provides a basis for investigating more general mechanisms of stochastic oscillatory switching. Introducing feedback from the oscillator to the controller would remove the autonomous birth–death structure and require analysis of escape mechanisms in the full multidimensional state space. Such an extension would connect the present construction to the broader large-deviation theory of noise-induced transitions [17, 31]. Alternatively, modifying the controller-dependent oscillator parameter so that it crosses the Hopf bifurcation threshold would permit transitions between quiescent and oscillatory regimes. In an appropriate slow–fast parameter regime, this setting would provide a framework for investigating the interaction between stochastic switching, delayed bifurcation, and oscillation onset [32, 33]. These extensions are relevant to biological systems in which stochastic regulatory mechanisms induce transitions between distinct dynamical or phenotypic states [6].

Overall, the present study establishes an analytically tractable framework for separating the stochastic mechanism that initiates a transition from the dynamical criteria used to identify its completion. By combining deterministic stability analysis, exact birth–death statistics, large-volume asymptotics, and full-network stochastic simulations, we demonstrate that controller passage and confirmed oscillatory switching are related but distinct dynamical observables. The autonomous controller provides an exact reference against which the additional effects of oscillator dynamics, feedback, and history-dependent state definitions can be evaluated in more complex stochastic systems.

## Data and code availability

All Python scripts used to generate the numerical results, figures, and tables presented in this manuscript, together with the simulated ensemble data, will be made publicly available upon publication through the GitHub repository. The random seeds used for reproducibility are specified in Section 4.1. The complete simulated ensemble occupies approximately 45 MB in compressed form.

## Author contributions

All authors contributed equally to this work. All authors read and approved the final manuscript.

## Acknowledgments

N.A. acknowledges support from NIH/NCCIH grant R01AT013188 and NSF DMS grant #2619580. S.J.H. acknowledges partial support from NSF DMS grant #1853032 and the James Van Loo Postdoctoral Fellowship through the Michigan Center for Applied and Interdisciplinary Mathematics (MCAIM).

## Appendix

### A Finite-volume Drift and Covariance Structure

For a lattice state 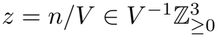, let *a*(*n*; *V* ) = (*a*_1_(*n*; *V* ), …, *a*_9_(*n*; *V* ))^T^ denote the propensity vector associated with the reaction network in Table 1. The infinitesimal drift of the concentration process *Z*^*V*^ is given by

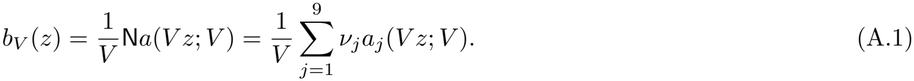

Using the mass-action propensities and the macroscopic vector field defined in (2.10), we obtain

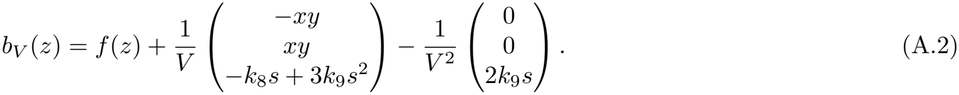

The finite-volume terms arise from the falling factorials in the stochastic mass-action propensities of reactions 5, 8, and 9. In particular,

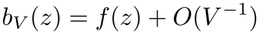

uniformly on compact subsets of the nonnegative concentration space, restricted to the concentration lattice. Whenever the required moments and integrability conditions are satisfied, the first moment of the concentration process obeys

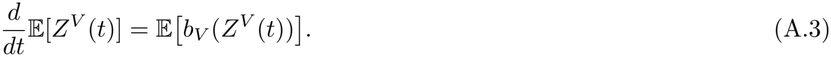

Owing to the nonlinear reaction kinetics, this equation is not closed in the first moments. The infinitesimal conditional covariance matrix is given by

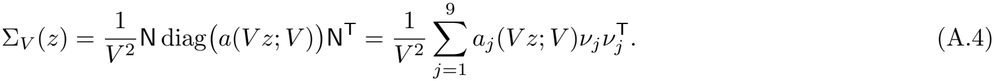

Writing *a*_*j*_ = *a*_*j*_(*V z*; *V* ), the covariance structure of the reaction network takes the form

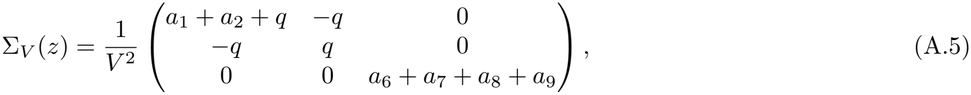

where *q* = *a*_3_ + *a*_4_ + *a*_5_. Let Δ_*h*_*Z*^*V*^ (*t*) = *Z*^*V*^ (*t* + *h*) − *Z*^*V*^ (*t*). Conditional on *Z*^*V*^ (*t*) = *z*, the first two infinitesimal moments satisfy

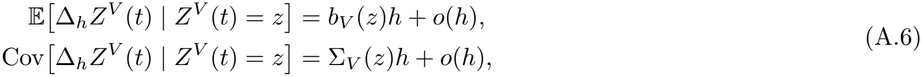

as *h* → 0. The density-dependence condition (2.9) further implies that

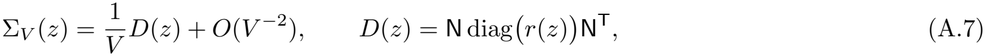

uniformly on compact subsets of the concentration lattice. Thus, the local concentration noise has characteristic amplitude *O*(*V* ^−1*/*2^).

The negative off-diagonal entries in the (*X, Y* ) block of (A.5) arise from the conversion reactions 3–5, which change the populations of *X* and *Y* in opposite directions. The vanishing *XS* and *Y S* entries reflect the absence of reaction events that simultaneously change the controller and oscillator populations. This infinitesimal covariance structure does not imply statistical independence between the controller and oscillator processes, since the propensity of reaction 4 depends on the controller population.

### B Proof of the periodic-orbit and Floquet-multiplier proposition

The following proof establishes Proposition 1.

*Proof. (a)* By the forward invariance established in Section 2.1,

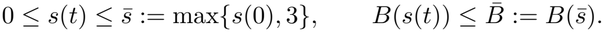

For positive constants *Y* and *c*, define

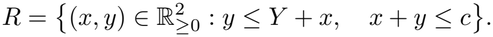

On the boundary *y* = *Y* + *x*,

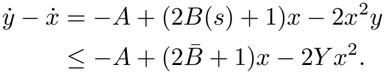

The right-hand side is strictly negative whenever

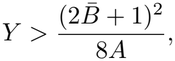

since the corresponding quadratic polynomial has negative discriminant and negative leading coefficient. On the boundary *x* + *y* = *c*, the inequality *y* ≤ *Y* + *x* implies

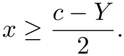

Consequently, if *c > Y* + 2*A*, then

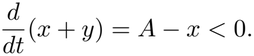

Together with the forward invariance of the nonnegative orthant, these inequalities establish the forward invariance of 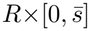. Choosing

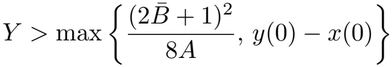

and

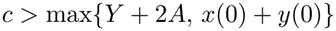

ensures that the initial condition belongs to this compact forward-invariant set. Hence every forward trajectory is bounded.

*(b)* The controller component of a periodic solution of (2.1) must itself be a periodic solution of the scalar autonomous equation 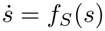. Since a scalar autonomous equation admits no nonconstant periodic solutions, it follows that

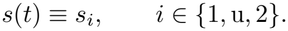

The remaining components satisfy the planar Brusselator equations with *B* = *B*(*s*_*i*_). For each controller equilibrium,

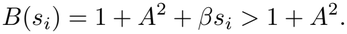

In this parameter regime, the planar Brusselator admits a unique attracting limit cycle [34]. Thus, each invariant plane 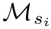 contains exactly one nonconstant periodic orbit. Since any periodic orbit of the full system must be contained in one of these planes, the three orbits Γ_1_, Γ_u_, and Γ_2_ exhaust the nonconstant periodic orbits of (2.1).

(c) Along the periodic orbit Γ_*i*_, the Jacobian of (2.1) has the block upper-triangular structure

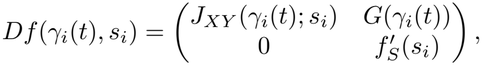

where

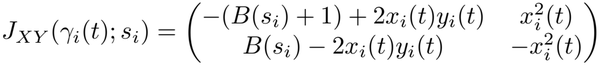

and

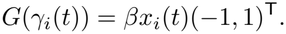

Let Φ_*XY,i*_(*t*) be the fundamental matrix of the planar variational equation, normalized by Φ_*XY,i*_(0) = *I*_2_. The monodromy matrix of the full variational system is therefore of the form

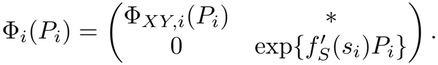

The planar monodromy matrix has a trivial multiplier equal to 1, associated with the tangent direction 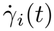. By Liouville’s formula, its remaining multiplier satisfies

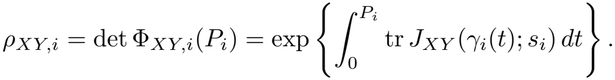

Substitution of the trace yields (2.12).

Finally, since 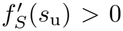, the transverse multiplier of Γ_u_ satisfies *ρ*_*S*,u_ *>* 1. In contrast, 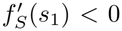 and 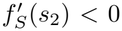 imply 0 *< ρ*_*S,i*_ *<* 1 for *i* = 1, 2. The stated stability conditions follow from Floquet theory [25].

### C Nonexplosion of the stochastic reaction network

**Nonexplosion**. We establish nonexplosion using a Foster–Lyapunov argument [35]. Consider the function *U* (*n*) = 1 + *n*. Its sublevel sets are finite, and its generator satisfies

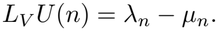

For fixed *V*, the right-hand side is a cubic polynomial in *n* with negative leading coefficient −*k*_9_*/V* ^2^. Consequently, there exists a finite constant *C*_*V*_ ≥ 0 such that

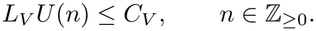

For the full reaction network, define

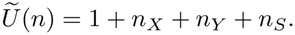

Using the generator in (2.6) and the stoichiometric changes in Table 1, we obtain

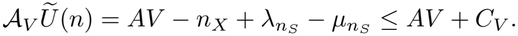

Let

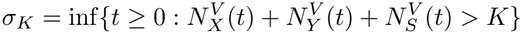

denote the first exit time from the finite set

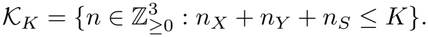

For an initial state *n* ∈ K_*K*_, the stopped Dynkin formula [35] yields

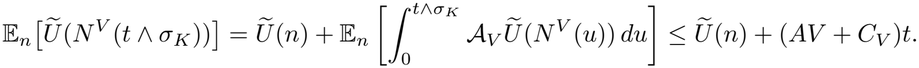

Thus, the full reaction network is nonexplosive, and the controller process *M*^*V*^ is consequently defined for all *t* ≥ 0.

### D Proof of the exact mean first-passage formulas

The following proof establishes Proposition 2.

*Proof. Upward passage:* Before reaching *h*_*V*_, the process remains in the finite set {0, …, *h*_*V*_ − 1}, from which *h*_*V*_ is accessible. Consequently, the mean first-passage time 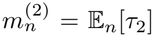 is finite and is the unique solution of the backward equation [26, Section 3.3]

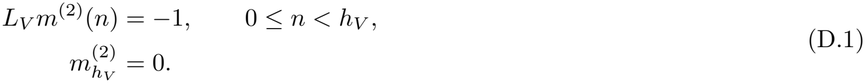

Introducing the successive differences

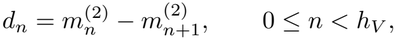

reduces (D.1) to

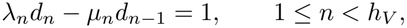

with the boundary relation *λ*_0_*d*_0_ = 1.

Multiplying by *w*_*n*_ and using the detailed balance identity

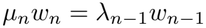

yields

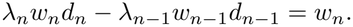

Summation, together with *w*_0_ = 1 and the boundary relation at *n* = 0, gives

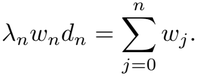

Since 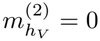, it follows that

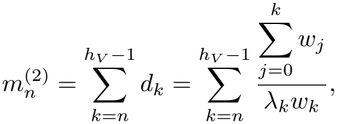

which establishes (3.8).

*Downward passage:* Define

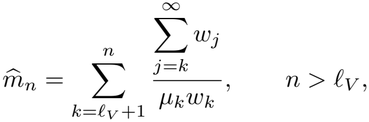

and set 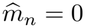 for *n* ≤ *ℓ*_*V*_ . The successive differences

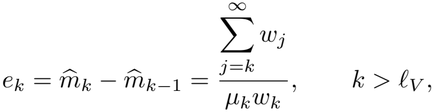

satisfy

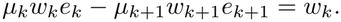

Using *µ*_*k*+1_*w*_*k*+1_ = *λ*_*k*_*w*_*k*_, we obtain

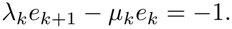

Thus, 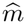 satisfies the backward equation

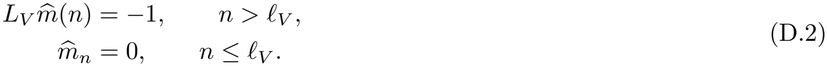

To identify 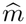 with the expected first-passage time, we first establish its boundedness. The asymptotic relation

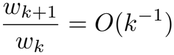

implies

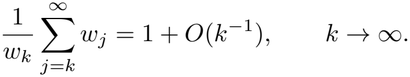

Since *µ*_*k*_ = *O*(*k*^3^) and *µ*_*k*_ ∼ *k*_9_*k*^3^*/V* ^2^, it follows that

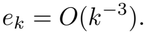

Consequently,

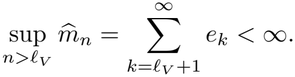

For *K > n*, introduce the stopping time

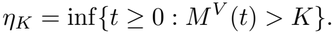

Applying the stopped Dynkin formula to 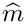 and using (D.2) gives

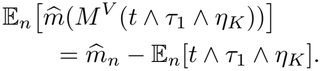

By nonexplosion and the boundedness of 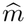, bounded and monotone convergence allow passage to the limit *K* → ∞, yielding

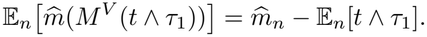

Since 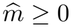, monotone convergence as *t* → ∞ gives

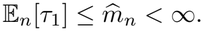

In particular, *τ*_1_ *<* ∞ almost surely. Moreover, the unit jump size implies *M*^*V*^ (*τ*_1_) = *ℓ*_*V*_, and hence 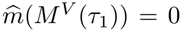. A further application of bounded convergence therefore gives

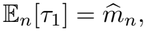

which establishes (3.9).

The cumulative stationary weights in (3.8) and (3.9) account for excursions away from the target region prior to first passage. In particular, the downward passage problem is posed on an unbounded state space. Writing 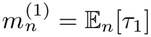, the identity

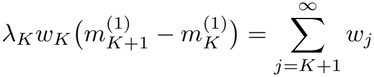

implies the vanishing tail-flux condition

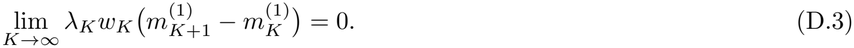

An absorbing boundary imposed at a finite upper cutoff would instead introduce an additional target state and alter the first-passage problem. Numerical evaluation of (3.9) therefore requires a controlled truncation of the infinite stationary-weight sums, as described in Section 3.4.

### E Proof of the large-volume asymptotic results

The following proof establishes Proposition 3.

*Proof*. We first establish a uniform asymptotic estimate for the stationary weights in (3.3).

Choose *M >* max{*s*_2_, *s*_0_} sufficiently large that *λ*(*s*)*/µ*(*s*) *<* 1*/*2 for all *s* ≥ *M* . For 1 ≤ *k* ≤ ⌊*MV* ⌋, the birth and death rates in (3.1) satisfy

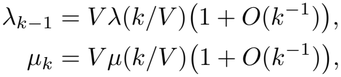

uniformly in *k* as *V* → ∞. Consequently,

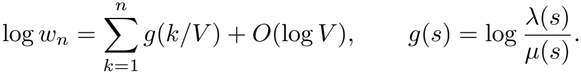

Writing 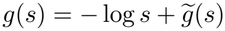, where 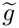 is smooth on [0, *M* ], Stirling’s formula and a uniform Riemann-sum estimate give

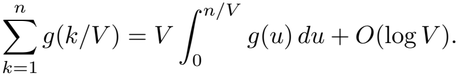

Since *g* = −Φ^′^, it follows that

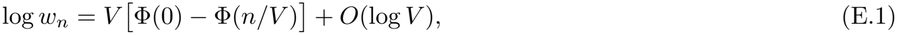

uniformly for 0 ≤ *n* ≤ ⌊*MV* ⌋.

Furthermore, by increasing *M* if necessary, the explicit birth and death rates ensure that

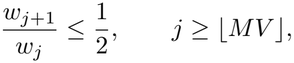

for all sufficiently large *V* . Hence, for 0 ≤ *k* ≤ ⌊*MV* ⌋,

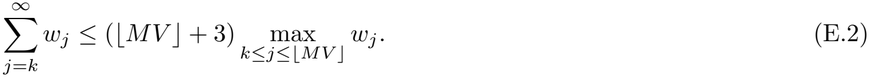

#### (a) *Upward passage*. By (3.8),

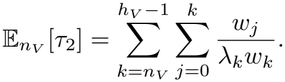

The number of summands is *O*(*V* ^2^). Using (E.1) and the bound *λ*_*k*_ ≥ *k*_6_*V*, each summand satisfies

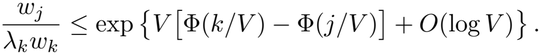

The monotonicity of Φ and the ordering *s*_1_ *< s*_L_ *< s*_u_ *< s*_H_ *< s*_2_ imply that

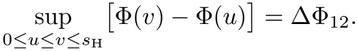

Consequently,

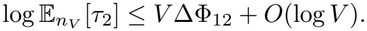

For the corresponding lower bound, retain the summand with

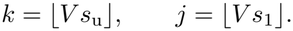

Since *s*_0_ *< s*_u_ *< s*_H_, this summand is admissible for all sufficiently large *V* . Applying (E.1) and using *λ*_*k*_ = *O*(*V* ) gives

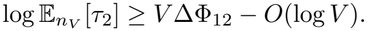

Combining the upper and lower bounds establishes (3.13).

#### (b) *Downward passage*. The exact expression (3.9) gives

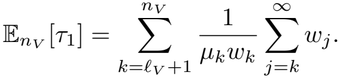

By the tail estimate (E.2),

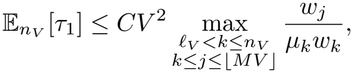

where *C >* 0 is independent of *V* . Since *µ*_*k*_ ≥ *k*_7_*k* and *k > ℓ*_*V*_, the factor 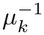 contributes at most a logarithmic correction to the exponent.

The monotonicity of Φ and the fact that *s*_2_ is its global minimizer imply

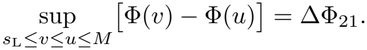

Consequently, (E.1) yields

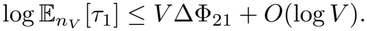

For the lower bound, retain the contribution corresponding to

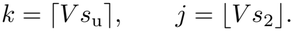

This contribution is admissible for all sufficiently large *V* because *s*_0_ *> s*_u_. Applying (E.1) gives

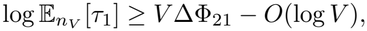

which establishes (3.14).

#### (c) Stationary probabilities

The quasi-potential satisfies

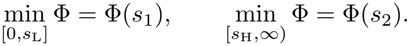

Moreover,

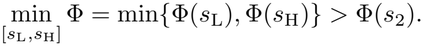

Using the stationary probabilities in (3.6), the uniform estimate (E.1), and the tail estimate (E.2), we obtain

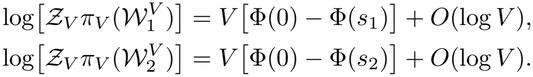

Subtracting these expressions establishes (3.15).

Define the intermediate controller region by

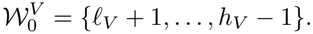

Its unnormalized stationary mass satisfies

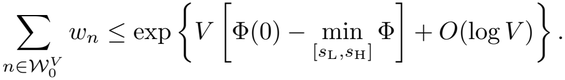

Since Φ(*s*_2_) *<* Φ(*s*_1_) and 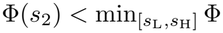, both ratios

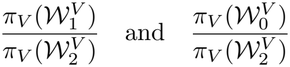

converge to zero as *V* → ∞. Normalization of the stationary distribution then gives 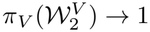.

### F Numerical evaluation and validation of the exact controller statistics

#### F.1 Truncation and backward-equation checks

#### Numerical evaluation of the exact formulas

The stationary weights and cumulative sums in (3.3) and (3.8)–(3.9) were evaluated in logarithmic form using cumulative log-sum-exp summation. The infinite sums were truncated at *K* = 12*V* for the integer volumes considered here.

For this cutoff, the successive weight ratios satisfy

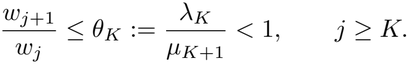

Consequently, the omitted stationary weight is bounded by

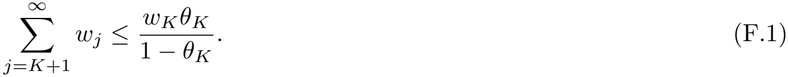

The corresponding relative tail bound is below 10^−158^ at *V* = 100 and decreases further at the larger volumes reported in Table 3.

For the downward first-passage expression, let 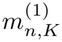 denote the approximation obtained by truncating each inner sum in (3.9) at *K*, with *K* ≥ *n*. The truncation error satisfies

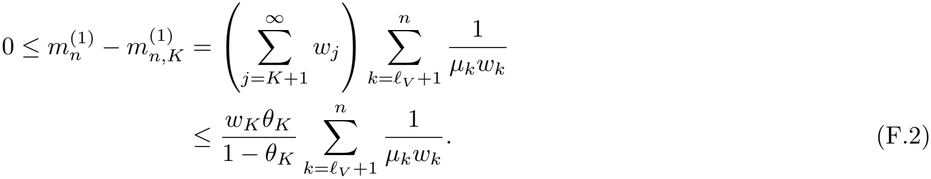

This estimate provides an explicit control of the truncation error in the infinite-state first-passage problem.

As an additional numerical consistency check, the mean first-passage times at *V* = 100, 200, and 400 were computed by solving the corresponding backward equations (D.1) and (D.2). The numerical solutions agree with the stationary-weight formulas to a relative accuracy of 10^−11^ or better.

#### F.2 Spectral evaluation of first-passage distributions

By reversibility of the controller process, the finite-dimensional killed generator is diagonally similar to a symmetric tridiagonal matrix. The survival probabilities were evaluated through spectral decomposition of this symmetrized generator, using a reflecting upper boundary at *K* = 6*V* for the downward passage problem. Increasing the cutoff to *K* = 8*V* changes the computed first-passage probabilities ℙ_*n*_(*τ*_1_ ≤ 5000) by at most 5 × 10^−11^ for the simulated volumes. The mean first-passage times obtained from the spectral representation also reproduce the values in Table 3.

#### F.3 Validation against full-network simulations

##### Validation of the full-network simulations

Since the controller process is an exact Markov projection of the full stochastic reaction network, the distribution of its first entry into the opposite controller region must coincide with the first-passage distribution determined by (3.19).

Figure F.1 compares these distributions with the empirical first-passage distributions obtained from the full-network stochastic simulation algorithm described in Section 4.1. For each volume *V* = 100, 200, and 400, the ensemble consists of 1000 trajectories initialized in each deterministic controller branch. All trajectories are observed over the common time interval [0, 5000].

The Kolmogorov distances between the theoretical and empirical cumulative distributions over the observation interval range from 0.022 to 0.038, with associated *p*-values of at least 0.11. The observed passage probabilities and restricted mean first-passage times are also consistent with the theoretical values within the reported sampling uncertainty (Table F.1).

**Figure F.1:**
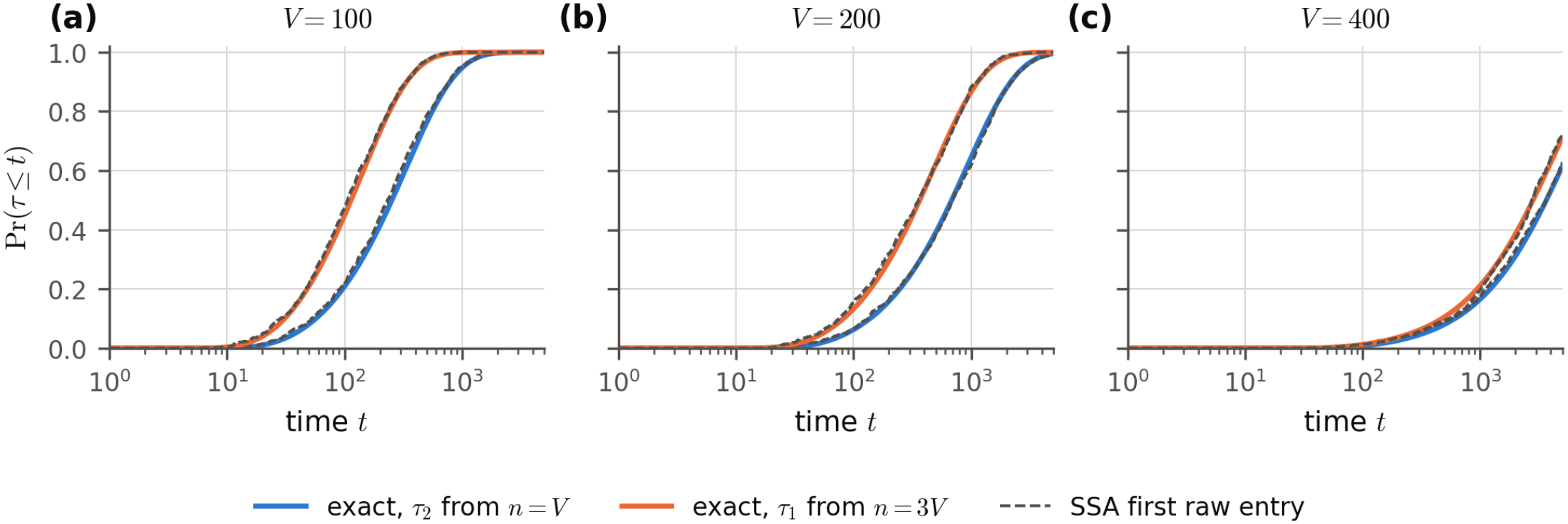
Comparison of the theoretical controller first-passage distributions with empirical distributions obtained from the full stochastic reaction network. Solid curves represent the cumulative first-passage probabilities computed from the killed generator (3.19) for upward passage from *n* = *V* to 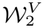 and downward passage from *n* = 3*V* to 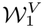. Dashed step functions represent the corresponding empirical cumulative distributions obtained from 1000 stochastic trajectories per initial controller state, observed until *T* = 5000. The increasing reaction volume shifts the first-passage distributions toward longer transition times, resulting in a greater proportion of trajectories without passage within the observation interval. The agreement between the theoretical and empirical distributions provides a numerical validation of the controller dynamics within the full-network stochastic simulations.

**Table F.1:** Exact controller first passage versus the first raw entry into the opposite region in the full-network SSA (1000 paths per starting branch, *T* = 5000). Exact values from (3.8)–(3.19); *τ* ∧ *T* = min{*τ, T* }. Hit counts carry two-sided 95% Clopper–Pearson intervals, restricted means ±1.96 standard errors. *D* is the Kolmogorov distance on [0, *T* ]; its *p*-value ignores truncation at *T* and is conservative.

| *V* | Passage | Exact 𝔼*τ* | Exact Pr(*τ* ≤ *T*) | SSA hits [95% CI] | Exact 𝔼(*τ* ∧ *T*) | SSA *τ* ∧ *T* | *D* | *p* |
|---|---|---|---|---|---|---|---|---|
| 100 | *τ*<sub>2</sub>, *n* = *V* | 355.1 | 1.0000 | 1000/1000 [0.996, 1.000] | 355.1 | 339.0 ± 20.5 | 0.038 | 0.11 |
| 100 | *τ*<sub>1</sub>, *n* = 3*V* | 156.2 | 1.0000 | 1000/1000 [0.996, 1.000] | 156.2 | 150.5 ± 8.4 | 0.036 | 0.14 |
| 200 | *τ*<sub>2</sub>, *n* = *V* | 967.8 | 0.9952 | 994/1000 [0.987, 0.998] | 963.4 | 987.2 ± 57.8 | 0.028 | 0.41 |
| 200 | *τ*<sub>1</sub>, *n* = 3*V* | 513.9 | 1.0000 | 1000/1000 [0.996, 1.000] | 513.9 | 505.5 ± 29.6 | 0.030 | 0.33 |
| 400 | *τ*<sub>2</sub>, *n* = *V* | 5253.8 | 0.6137 | 626/1000 [0.595, 0.656] | 3249.0 | 3193.1 ± 111.3 | 0.022 | 0.72 |
| 400 | *τ*<sub>1</sub>, *n* = 3*V* | 4046.4 | 0.7102 | 721/1000 [0.692, 0.749] | 2888.7 | 2886.5 ± 107.8 | 0.027 | 0.47 |

### G Additional details on the angular singularity

The numerical angular convention is specified in Section 4.2.

For the reaction volumes considered here, *c*_2_ does not belong to the concentration lattice, since

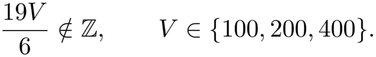

In contrast, *c*_1_ is a lattice point at all three volumes.

During visits to 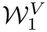, the oscillator was recorded at *c*_1_ following approximately 1.07 × 10^5^, 3.50 × 10^4^, and 4.97 × 10^3^ reaction events at *V* = 100, 200, and 400, respectively. These correspond to approximately 54, 18, and 2.5 such reaction-event observations per trajectory.

The assigned angle at the singularity can affect the wrapped angular increments associated with entry into and departure from the center. In particular, changing this convention can alter the accumulated rotation by integer multiples of 2*π* after a completed passage through the center. The sensitivity of the confirmed-state statistics to alternative conventions at the angular singularity is not examined here.

